# Temporal adaptations of neural stem cells drive brain sparing during fetal growth restriction

**DOI:** 10.64898/2026.12.07.771965

**Authors:** Ying Zhang, Patricia Serpente, Tommy Mau, Ryohei Iwata, Malgorzata Broncel, Stefan Boeing, Camille Charoy, Alejandro A. Candia, Ashley Zubkowski, Amanda N. Sferruzzi-Perri, Pierre Vanderhaeghen, Alex P. Gould

## Abstract

Fetal growth restriction affects one in seven pregnancies. It is often accompanied by brain sparing — a compensatory redistribution of growth that prioritizes the brain over peripheral organs. This is a critical adaptive response but its underlying mechanisms remain unclear. Here, we examine brain sparing in maternal malnutrition and hypoxia models of fetal growth restriction. In both models, we find that the embryonic tempo of neurogenesis is slowed. This strategy conserves proliferative neural stem cells (radial glia), enabling late-born progeny neurons and glia to catch up during subsequent development. Mechanistically, brain sparing requires induction of Activating Transcription Factor 4 (Atf4) in radial glia. In turn, Atf4 upregulates Discoidin Domain Receptor Tyrosine Kinase 2 (Ddr2), which is critical for sustaining radial glial proliferation and catch-up neurogenesis. These findings identify a molecular mechanism for brain sparing, revealing how neural stem cells temporally adapt to metabolic stress to safeguard the developing brain.

## Introduction

Inadequate nutrition and/or oxygen during development lead to fetal growth restriction (FGR) in about one in seven births worldwide ^1^. FGR, also known as intrauterine growth restriction, is often compatible with survival to adulthood but, when severe, leads to neonatal morbidity and mortality ^1,2^. In low-income countries, the primary pathophysiological driver of FGR is maternal malnutrition whereas in prosperous countries it tends to be placental insufficiency ^2–5^.

To cope with the metabolic stress of FGR, humans and other mammals have evolved a protective mechanism that prioritizes growth of the central nervous system (CNS) over that of other developing organs including the liver ^6,7^. This allometric scaling of organ growth elevates the brain-to-body ratio, a key clinical parameter used to diagnose asymmetric fetal growth restriction ^8^. The selective prioritization of brain growth is thought to be critical for FGR survival, but it is imperfect and does not protect all motor, cognitive or memory functions of the developing and adult brain ^9–11^. It is known that hypoxia associated with FGR can induce the fetal cerebral hemodynamic adaptation, also called the brain sparing reflex ^12–14^. In this adaptation to reduced oxygenation, the fetal cardiovascular system diverts blood flow away from peripheral vascular beds towards to CNS ^12,15^. This systemic hemodynamic response is thought to help maintain the supply of oxygen and nutrients to the developing brain. It remains unclear, however, if prioritized CNS growth during FGR, hereafter referred to as brain sparing, also requires local cellular mechanisms.

During mammalian CNS development, neural stem cells (NSCs) first generate neurons (neurogenesis) and then glia (gliogenesis) via a combined process termed neurogliogenesis that, in some brain regions, persists into adulthood ^16–18^. Early in the embryonic development of the dorsal telencephalon, NSCs correspond to neuroepithelial cells (NECs) and undergo symmetric divisions ^19^. NECs then progressively transform into radial glial cells (RGCs), which sit in the ventricular zone ^20,21^. In humans and other gyrencephalic animals, ventricular zone RGCs can give rise to outer radial glial cells (oRGCs) located in the outer subventricular zone of the developing neocortex ^22,23^. Radial glia proliferate and generate neurons either directly, or indirectly via intermediate progenitor cells (IPCs) that sit in the subventricular zone ^20,21,24^. During neurogenesis in the dorsal telencephalon, radial glia sequentially produce different subtypes of projection neurons that populate specific layers of the cortical plate in a temporally defined order ^25–28^. Projection neurons migrate from the ventricular and subventricular zones to the cortical plate in an inside-out pattern, whereby early-born neurons migrate to deep layers, whereas late-born neurons migrate to upper layers (reviewed by ^29,30,31^). Several of the factors that enable the multipotency of embryonic radial glia have now been identified ^31–34^. Once most radial glia have completed neurogenesis they then switch to gliogenesis, generating multipotent intermediate progenitor cells (MIPC) that produce oligodendrocytes and astrocytes, as well as some olfactory bulb interneurons ^31,34–36^.

Maternal low-protein and hypoxia models in rodents have been useful for studying the effects of FGR on the development of the brain and other organs ^37–48^. These models are reported to have either no significant change or a decrease in the proliferation of neural progenitors, or the neurospheres derived from them ^41,45,49^. Thus far, little is known about how maternal protein malnutrition or hypoxia alters the *in vivo* properties of RGCs, and no molecular mechanisms that regulate brain sparing have yet been identified.

Mechanistic target of rapamycin kinase (mTOR) is a component of a key signaling pathway that coordinates cell growth and proliferation with environmental inputs, such as nutrients, oxygen and growth factors ^50–55^. mTOR signaling is required for NSC proliferation, self-renewal, neurogenesis and gliogenesis during embryonic development ^56–59^. Persistent hyperactivation of mTOR complex 1 (mTORC1), however, promotes differentiation and apoptosis likely via downregulation of phosphorylated AKT serine/threonine kinase (AKT) and upregulation of hypoxia inducible factor 1 alpha (HIF1A) ^56,60–62^. In the developing human cerebral cortex, and also in human cerebral organoids, mTOR signaling is high in oRGCs and promotes their amplification, such that hypoactivation of this pathway is associated with lissencephaly ^63–66^. A major activator of the mTOR pathway is Insulin/IGF signaling, mediated by Phosphoinositide 3-kinase (PI3K) and AKT activation. Knock-out of Insulin-like Growth Factor 1 (*Igf1*) or its receptor *Igf1r* reduces brain growth during normal nutrient replete development ^67–69^. In both humans and rodents, FGR fetuses have lower levels of circulating insulin (Ins) and Insulin-like Growth Factors (Igfs) ^70,71^. In undernourished mice, however, Igf1 expression is locally upregulated in the neocortex and diencephalon after birth to maintain postnatal brain growth but it is unclear if this is relevant during the fetal period ^72,73^.

In this study, we use maternal low-protein and hypoxia models of FGR in mice to characterize neurogliogenesis in the dorsal cortex during brain sparing. Transcriptomics, proteomics and metabolomics approaches enable the identification of a signaling pathway induced in neural stem cells (radial glia) during maternal low-protein or hypoxic FGR. A combination of genetic and pharmacological methodologies reveal that components of this pathway are required in radial glia for timely self-renewal and neurogliogenesis, specifically during brain sparing. This study identifies the first, to our knowledge, neural stem cell mechanism dedicated to mammalian brain sparing.

## Results

### Sparing of brain growth during FGR

A maternal low-protein (LP) model of FGR in mice decreases body weight at embryonic day 18.5 (E18.5) by an average of 34%, compared to maternal standard chow (STD) controls (**Figures 1A** and **1B**) ^38^. In this FGR model, the growth trajectory of LP embryos diverges from that of STD counterparts after E15.5 (**Figure 1B**). From this stage onwards, allometric scaling is manifested as an increase in the brain-to-body weight ratio, indicative of brain sparing, and a decrease in the liver-to-body weight ratio (**Figures 1A**, **1C**, **1D** and **S1A**). Similar allometry is observed in both sexes and in two different inbred genetic backgrounds (**Figures 1C**, **S1B** and **S1C**). Within a staging accuracy of ∼0.5 days, the times at which the skin permeability barrier forms and the metacarpals ossify are similar between control and FGR embryos, indicating that there is little or no general delay of fetal development (**Figures S1D** and **S1E**). Similar to human FGR ^71,74^, the levels of insulin and Igf1/2 proteins in the fetal circulation were significantly decreased during murine FGR and there was also no local compensatory increase in *Igf1/2* mRNA expression in the fetal dorsal cortex (**Figures S1F** and **S1G**). Furthermore, in the dorsal cortex at E18.5, the fraction of Insulin Receptor (Insr) and Igf1r phosphorylated at tyrosine 972 and tyrosine 950 respectively, was significantly lowered, indicating a decrease in brain insulin/Igf receptor activity (**Figures S1H** and **S1I**). In summary, although insulin and Igf1/2 signaling are decreased during FGR, there is robust selective sparing of brain growth with little or no global developmental delay.

**Figure 1.**
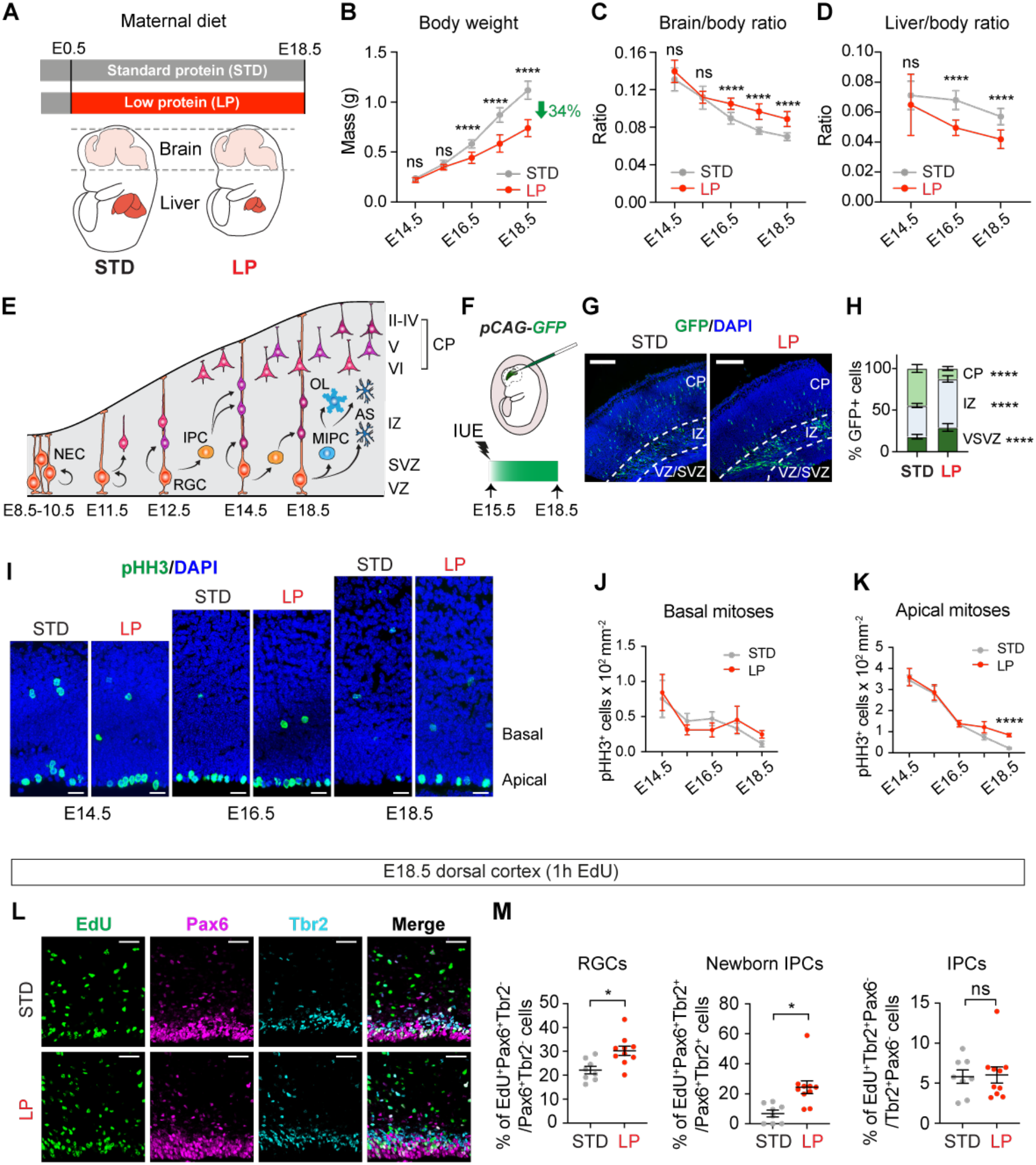
Brain sparing and increased RGC proliferation in the maternal LP model. (A) Design of the maternal low-protein model. The standard diet control group (STD) are exposed to a 19% protein maternal diet, and the low-protein experimental (LP) group are switched to a 4% protein diet on the day of vaginal plugging (E0.5). Schematics below depict LP embryos, showing growth restriction and allometric scaling (spared brain but not liver) compared to their larger STD counterparts. (B-D) Body weights, brain-to-body ratios and liver-to-body ratios of STD and LP fetuses in the C57BL/6J background from E14.5 to E18.5. All measurements and numbers of embryos and dams are given in **Table S1**. (E) Scheme showing neurogliogenesis in the dorsal cortex of the mouse brain. NEC, neural epithelial cells; RGC, radial glia cell; IPC, intermediate progenitor cell; MIPC, multipotent intermediate progenitor cell; OL, oligodendrocyte; AS, astrocyte; VZ, ventricular zone; SVZ, subventricular zone; IZ, intermediate zone; II-VI, neuron layer II-VI; CP, cortical plate. (F) Diagram showing injection of a GFP-expressing plasmid (*pCAG-GFP*) into the lateral ventricle at E15.5 and subsequent *in utero* electroporation (IUE) to label a subset of radial glial lineages. Analyses of IUE brains are done typically at E18.5. (G) Representative immunofluorescence staining for GFP (green) and DAPI (blue) in dorsal cortices of STD or LP embryos subjected to IUE with *pCAG-GFP*. The distribution of GFP^+^ cells is shown with dashed lines delineating the VZ/SVZ, IZ and CP. Scale bar, 200 μm. (H) Quantification of the percentage of GFP^+^ cells in each of the indicated VZ/SVZ, IZ and CP regions in (G) (n = 6 animals per group). (I) Representative immunofluorescence staining for pHH3 (green) and DAPI (blue) in dorsal cortices of STD or LP embryos from E14.5 to E18.5. Scale bar, 25 μm. (J and K) Quantification of the numbers of basal and apical mitoses in (I) (n = 6 – 11 animals from 3 – 9 dams). (L) E18.5 dorsal cortices of STD and LP embryos labelled for EdU (green), Pax6 (magenta) and Tbr2 (cyan). EdU was administrated 1 hour before analysis. Scale bar, 50 μm. (M) Quantification of the percentage of EdU^+^ cells in the pool of RGCs, newborn IPCs or IPCs in (L) (n = 8 to 10 animals from 3 to 7 dams per group). Data are presented as mean ± SD for (B) – (D) and mean ± SEM for (H), (J), (K) and (M). p values were calculated using a linear mixed-effects model (see Methods). *p < 0.05; ****p < 0.0001; ns, not significant. See also **Figures S1** and **S2**, and **Table S1**.

### Neurogliogenesis decelerates during brain sparing, preserving radial glia for subsequent production of late neuronal and glial fates

We next analyzed the consequences of FGR on neurogliogenesis (**Figure 1E**). As a first step, we determined that FGR did not alter the numbers of apoptotic cells in the neocortex, as detected with terminal deoxynucleotidyl transferase dUTP nick end labelling (TUNEL) or with an antibody to cleaved Caspase 3 (**Figures S2A** - **S2D**). To evaluate the impact of FGR on neurogliogenesis during the critical embryonic time window when body growth slows and there is brain sparing, RGCs were lineage-labelled with GFP at E15.5 via *in utero* electroporation (IUE) and then analyzed at E18.5 (**Figure 1F**). This revealed that FGR significantly increases the proportion of GFP^+^ cells in progenitor regions (ventricular, subventricular and intermediate zones) at the expense of those in the cortical plate, where neurons reside (**Figures 1G** and **1H**). For neural stem and progenitor cells, FGR did not substantially alter the number of basal (subventricular) mitoses, marked with phospho-Histone H3 (pHH3) (**Figures 1I** and **1J**). Strikingly, however, FGR led to more numerous apical (ventricular surface) mitoses in the dorsal cortex at E18.5 but not at earlier embryonic stages (**Figures 1I** and **1K**). This brain increase is tissue specific as we found that FGR decreased mitoses in the liver at E18.5 (**Figures S2E** and **S2F**).

Quantifications of progenitors incorporating 5-ethynyl-2′-deoxyuridine (EdU^+^ cells) within an hour at E18.5 revealed higher numbers of proliferating RGCs (Pax6^+^Tbr2^-^ cells) and newborn IPCs (nIPCs, Pax6^+^Tbr2^+^ cells) but not IPCs (Pax6^-^Tbr2^+^ cells) (**Figures 1L** and **1M**). Similarly, FGR significantly increased the numbers of RGCs at E17.5 and E18.5, and it also elevated the percentage of cells showing the characteristics of nIPCs (Tbr2^+^Pax6^+^/Pax6^+^ cells) at E18.5, although numbers of IPCs (Tbr2^+^Pax6^-^ cells) did not change significantly (**Figures 2A** - **2D, S2G** and **S2H**). In contrast, there is a late-stage specific FGR deficit in the numbers of Egfr^+^Olig2^+^ MIPCs (**Figures 2E** and **2F**), progenitors that produce astrocytes and oligodendrocytes ^20,31,75–78^. These findings suggest that, during late embryogenesis, FGR slows down depletion of the radial glial pool and prolongs the production of neuronal progenitors at the expense of glial progenitors. Importantly, in terms of differentiated neurons at E18.5, FGR moderately decreases the numbers of upper-layer subtypes (Satb2^+^ cells), which are born late, but does not alter the numbers of deep-layer subtypes (Tbr1^+^ or Ctip2^+^ cells) produced at earlier stages (**Figures 2G** – **2I**). Strikingly, however, cross-fostering FGR pups with STD-fed dams indicated that the numbers of Satb2^+^ upper layer neurons and also astrocytes (GFAP^+^ cells) catch up to those of controls by postnatal day 7 (P7), a recovery that is stably maintained into adulthood (P42) (**Figures 2J** – **2M**). Hence, late embryonic deceleration of neurogliogenesis during brain sparing may be an adaptative feature of stem cells that enables moderate embryonic shortfalls in upper layer neurons and glial progenitors to be restored during subsequent development.

**Figure 2.**
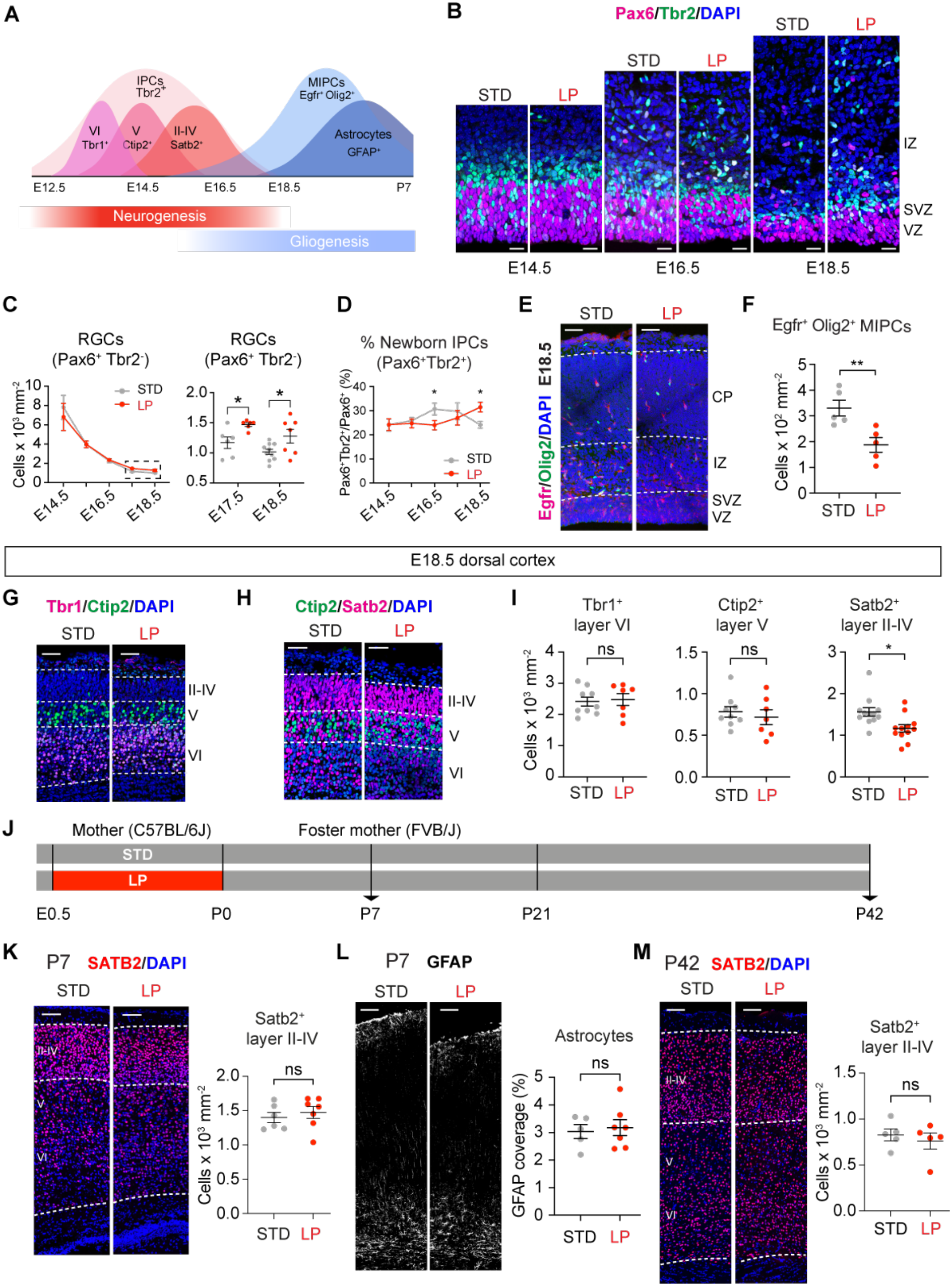
Maternal LP slows RGC pool depletion and late neurogliogenesis. (A) Schematic showing the sequential waves of neurogenesis and then switching to gliogenesis subsequently. Cell marker(s) were indicated for each cell type. (B) Representative immunofluorescence staining for Pax6 (magenta), Tbr2 (green) and DAPI (blue) in dorsal cortices of STD and LP embryos from E14.5 to E18.5. Scale bar, 50 μm. (C and D) Quantification of the numbers of Pax6^+^Tbr2^-^ radial glia, and the percentage of Pax6^+^Tbr2^+^ newborn IPCs in (B) (n = 4 to 10 animals from 4 to 9 dams per group). (E) Representative immunofluorescence staining for Egfr (magenta), Olig2 (green) and DAPI (blue) in dorsal cortices of STD and LP embryos at E18.5. Scale bar, 50 μm. (F) Quantification of the numbers of Egfr^+^Olig2^+^ MIPCs in (E) (n = 5 animals from 5 dams per group). (G and H) Representative immunofluorescence staining for Tbr1 (magenta), Ctip2 (green) and DAPI (blue); and Ctip2 (green), Satb2 (magenta) and DAPI (blue) in dorsal cortices of STD and LP embryos at E18.5. Dashed lines demarcate the indicated cortical layers. Scale bar, 50 μm. (I) Quantification of the numbers of layer-specific neuronal subtypes in (G and H) (For Tbr2 and Ctip2 staining, n = 7 to 9 animals from 5 to 6 dams per group; For Satb2 and Ctrip2 staining, n = 12 animals from 6 to 7 dams per group). (J) Schematic of the fostering paradigm used for postnatal sample collection at day 7 and 42 (P7 and P42). (K) Juvenile dorsal cortices of STD and LP neonates at P7 labelled with Satb2 (red) and DAPI (blue) and corresponding quantifications of layer II-IV Satb2^+^ neurons (n = 6 STD neonates and 7 LP neonates). (L) Juvenile dorsal cortices of STD and LP neonates at P7 labelled with GFAP (gray) to mark astrocytes, and the coverage of the GFAP^+^ area was quantified (n = 5 STD neonates and 7 LP neonates). (M) Adult dorsal cortices of adult STD and LP offspring at P42 labelled with Satb2 (red) and DAPI (blue) and corresponding quantifications of layer II-IV Satb2^+^ neurons (n = 5 animals per group). Data are presented as mean ± SEM. For (C), (D), (I), (K) and (L), p values were calculated using a linear mixed-effects model (see Methods). For (F) and (M), an unpaired two-tailed Student’s *t* test was used. *p < 0.05; **p < 0.01; ns, not significant. See also **Figure S2**.

### *Atf4* and its anabolic targets are induced in the cortex during brain sparing

To identify the molecular mechanisms by which neurogenesis adapts during FGR, the E18.5 dorsal cortices of STD versus LP fetuses were compared using transcriptomics, proteomics, phosphoproteomics and metabolomics (**Figures 3A** - **3D**). This revealed three gene ontology (GO) terms significantly enriched during FGR in both the transcriptomics and proteomics data sets: one-carbon metabolism (GO:0006730), L-serine biosynthesis (GO:0006564) and amino acid biosynthesis (GO:0008652) (**Figures 3E** and **3F**). Consistent with this, the metabolomics data showed that L-serine and L-glycine, two amino acids that feed into one-carbon metabolism ^79^, as well as several other amino acids, are increased rather than decreased in the dorsal cortex during FGR (**Figures 3D** - **3F**). Given that the FGR model involves dietary protein restriction, it is surprising that we only detected statistically significant decreases in two amino acids, threonine and methionine, both of which are essential (**Figure 3D**). This suggests that the cortical levels of many amino acids can be efficiently buffered by the mother and/or fetus. Many of the genes contained in the three enriched GO terms are known targets of Activating Transcription Factor 4 (Atf4) ^80–82^. Atf4 is a major effector of the integrated stress response (ISR), a translational reprogramming that switches cells from bulk protein synthesis to stress-adaptive gene expression ^83–86^. Targets of *Atf4* that we found to be upregulated in the dorsal cortex during FGR include the mRNAs for Pyrroline-5-Carboxylate Reductase 1 (*Pycr1*) and Stanniocalcin 2 (*Stc2*), as well as the proteins or phosphoproteins for Aldehyde Dehydrogenase Family 18 Member A1 (Aldh18a1), Methylenetetrahydrofolate Dehydrogenase 2 (Mthfd2), Asparagine Synthetase (Asns), Discoidin Domain Receptor Tyrosine Kinase 2 (Ddr2) and Eukaryotic Translation Initiation Factor 4E-Binding Protein 1 (4E-BP1) (**Figures 3A** - **3C)**. Moreover, *Atf4* itself is one of the most highly upregulated mRNAs in LP versus STD fetuses in the spared dorsal cortex but not in the unspared liver (**Figures 3A** and **3G**). FGR markedly upregulates *Atf4* mRNA throughout the dorsal cortex at E18.5 but the most abundant transcripts are found in the ventricular/subventricular progenitor zone, where RGCs reside (**Figure 3H**). Importantly, *Atf4* is induced at the mRNA level during FGR, which is not the case for the integrated stress response (ISR), where *Atf4* is primarily upregulated at the translational level ^83,87,88^. During the ISR, an increase in the phosphorylated form of eukaryotic translation initiation factor 2α (p-eIF2α^S^^51^) drives translation of Atf4 ^89^. FGR did not, however, alter p-eIF2α^S^^51^ or total eIF2α expression in the dorsal cortex, despite a marked increase in Atf4 protein (**Figures 3I** and **3J**). Hence, FGR upregulates *Atf4* mRNA in neural progenitors at E18.5 without inducing increased p-eIF2α associated ISR.

**Figure 3.**
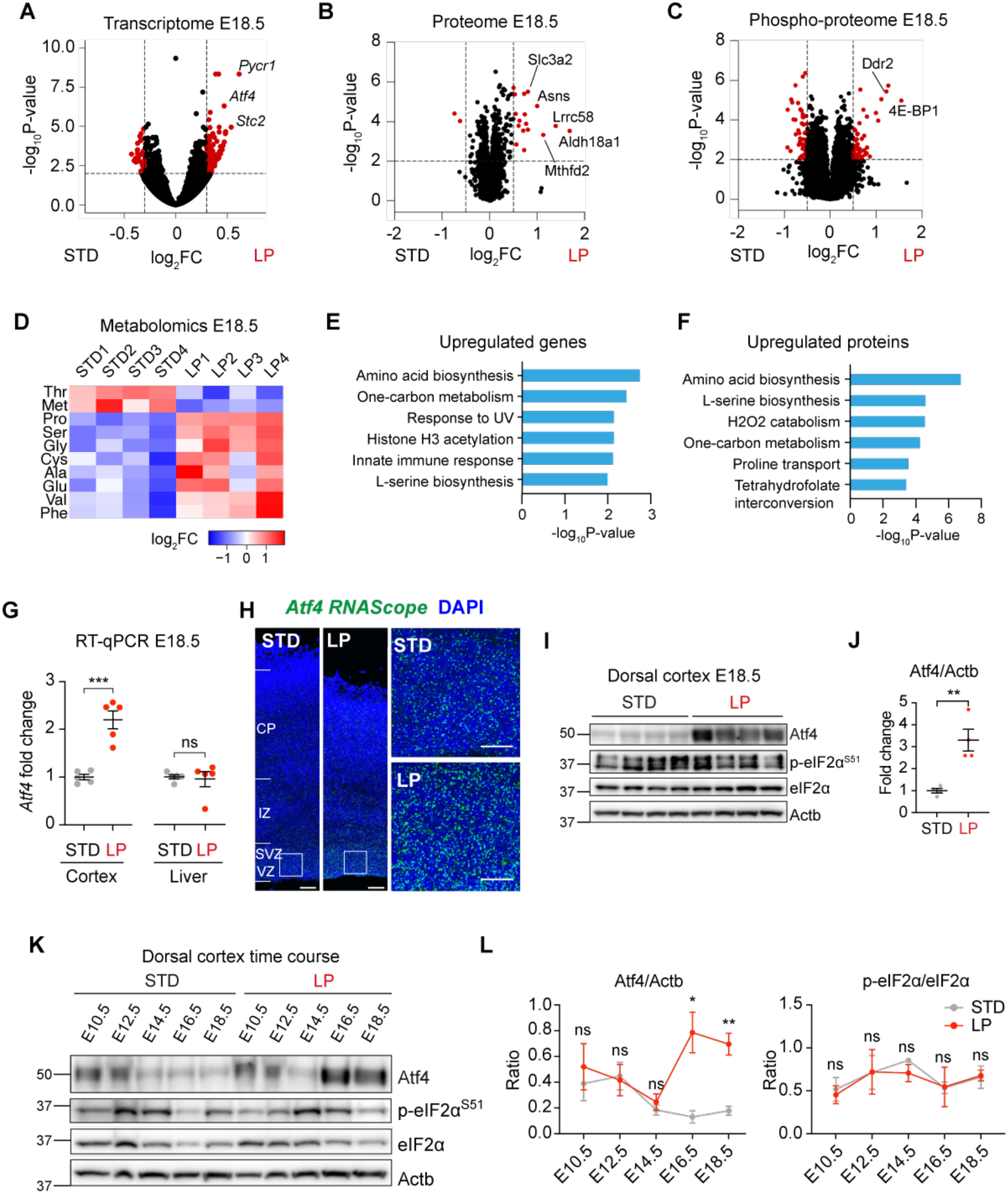
*Atf4* mRNA is upregulated in radial glia during brain sparing. (A) Volcano plot of the differences in the transcriptomes of STD and LP dorsal cortices at E18.5. Each dot represents a single gene, and all significantly changed mRNAs are highlighted in red. A transcript is considered significantly changed if its *p*-value is < 0.01, and log_2_ fold change is >0.3 or <-0.3 (n = 5 animals from 5 dams per group). (B and C) Volcano plot of the difference in peptide (B) or phosphopeptide (C) abundance of proteins between STD and LP dorsal cortex at E18.5. All significantly changed proteins or phosphoprotein sites are highlighted in red. A protein/phosphosite is considered significantly changed if its *p*-value is < 0.01, and log_2_ fold change is >0.5 or <-0.5 (n = 5 animals from 5 dams per group). (D) Heatmap depicting amino acids with significant changes in abundance between STD and LP dorsal cortex at E18.5, as measured by GC-MS (n = 4 animals from 4 dams per group). (E and F) Gene ontology (GO) analyses using the online tool DAVID with lists of genes corresponding to all significantly upregulated mRNAs (E) or proteins (F). Top six enriched GO biological process terms (y-axis) and p-values (x-axis) are shown. The full GO analysis is available in **Table S3**. (G) *Atf4* mRNA expression levels measured by RT-qPCR from dorsal cortical and liver extracts of E18.5 STD and LP animals (n = 5 animals from 5 dams per group). (H) *Atf4* mRNA expression measured by RNAscope in dorsal cortices of E18.5 STD and LP embryos. Scale bar represents 50 μm for overviews (left) and 25 μm for zoomed images (right). (I) Protein expression in dorsal cortical extracts from E18.5 STD and LP embryos, detected by western blots and normalized to β actin (Actb). (J) Quantification of (I) showing the fold change of Atf4 protein expression in the LP compared to the STD dorsal cortex (n = 4 animals from 4 dams per group). (K) Representative western blot of the expression of the indicated proteins in STD and LP dorsal cortical extracts from E10.5 to E18.5. (L) Quantification of the relative expression of p-eIF2α(S51), normalized to total eIF2α, and Atf4, normalized to Actb, from (K) (n = 3 independent experiments). Data are presented as mean ± SEM. Unpaired two-tailed Student’s *t* tests were used. *p < 0.05; **p < 0.01; ***p < 0.001; ns, not significant. See also **Figure S3**.

During embryonic brain development on a standard maternal diet, Atf4 protein is expressed at high levels from E10 to E12 but gradually declines thereafter ^90,91^. We therefore conducted an Atf4 protein time course during FGR and observed that although the initial decline in expression from E12.5 to E14.5 was unaffected, at later stages there was pronounced induction of Atf4 (**Figures 3K** and **3L**). Importantly, this late FGR-specific upregulation of Atf4 was not accompanied by any significant changes in the levels of phosphorylated eIF2α, total eIF2α, or their ratio (**Figures 3K** and **3L**). These findings show that FGR increases the expression of *Atf4* mRNA and protein in cortical progenitors from ∼E14.5 onwards, correlating with the time at which it starts to slow overall embryonic growth (**Figure 1B**). *Atf4* mRNA upregulation in neural progenitors is therefore a plausible driver of brain sparing, and it is unlikely to be triggered by the p-eIF2α-dependent ISR.

### mTORC1 is required for Atf4 induction and neural progenitor divisions during brain sparing

Previous studies in cultured cells have shown that mTORC1 signaling can upregulate *Atf4* at the transcriptional level, rather than at the translational level typical of the p-eIF2α-dependent ISR ^81,84,85,92^. The mTORC1-Atf4 pathway induces a smaller number of *Atf4* target genes than the p-eIF2α-Atf4 network and this results in an anabolic response rather than the ISR ^84,85,92–95^ (**Figure 4A**). We found a highly significant (FDR<0.0001) gene set enrichment analysis (GSEA) score in the dorsal cortex during FGR for mTORC1 but not p-eIF2α dependent Atf4 targets (**Figure 4B**). Consistent with this, quantification of individual gene expression in the dorsal cortex during FGR also indicated substantial mRNA and protein upregulation of mTORC1-Atf4 targets, including those regulating one carbon metabolism and amino acid synthesis/transport (**Figures S3A** and **S3B**). Targets of the unfolded protein response in the endoplasmic reticulum (UPR^ER^), however, were not significantly induced in the dorsal cortex during FGR except for *Chop*, which was modestly upregulated at the mRNA but not protein level (**Figures S3A** and **S3B**). In the liver, Atf4 protein was barely detected, and only a subset of mTORC1-Atf4 targets was weakly induced by FGR at the mRNA level, including *Pycr1*, which was not detectably increased at the protein level (**Figures S3C** and **S3D**). *Atf6*, a key effector of the UPR^ER^, was also significantly upregulated in LP livers (**Figure S3C**). These results demonstrate that brain sparing during FGR upregulates Atf4 as part of a genetic program more closely related to an anabolic mTORC1 than a p-eIF2α ISR pathway. Consistent with this, a treatment regimen with the mTORC1 inhibitor rapamycin ^96^ at E16.5 and E17.5 significantly decreased fetal growth of the brain, but not the liver or the body during FGR (**Figures S3E** - **S3G**). This degree of rapamycin exposure is sufficient to inhibit phosphorylation of ribosomal protein S6 (p-RPS6^S235/236^), a substrate for the mTORC1 target S6 kinase 1 (S6K1), in the dorsal cortex (**Figure 4C**). Importantly, it also blocked FGR-dependent upregulation of brain *Atf4* mRNA and protein, yet it did not significantly change liver *Atf4* mRNA (**Figures 4C** - **4F**). In the dorsal cortex, rapamycin also blocked FGR induction of the translation factor 4E-BP1, a transcriptional target of Atf4 ^97^ (**Figures 4C** and **4D**). Furthermore, it decreased the apical mitotic index of the dorsal cortex at E18.5, again specifically during FGR (**Figures 4F** and **4G**). Taken together, these results demonstrate that mTORC1 signaling is required for FGR-dependent increases in Atf4 mRNA and neural progenitor divisions in the dorsal cortex.

**Figure 4.**
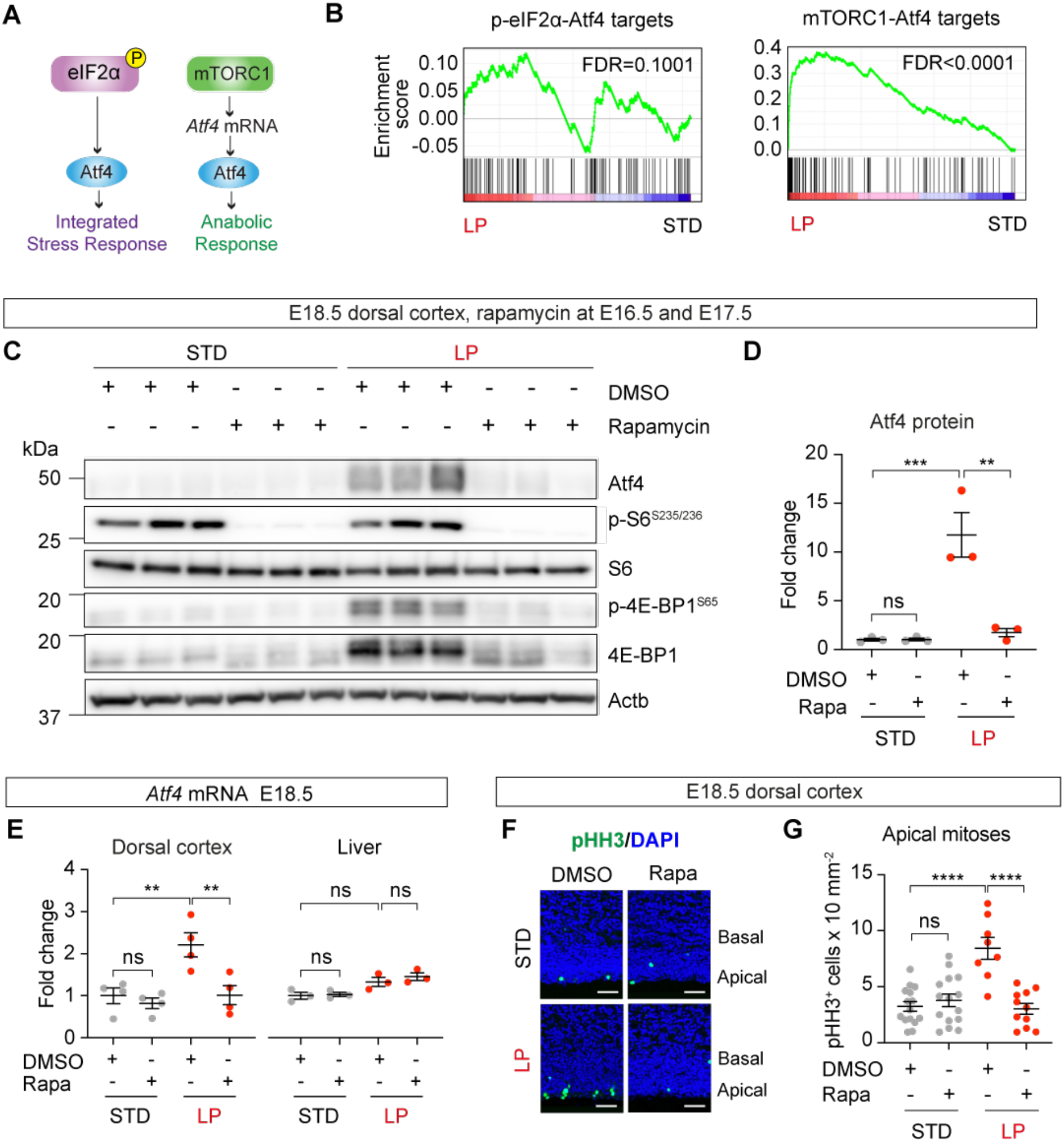
mTORC1 activity is required to upregulate cortical *Atf4* expression during brain sparing. (A) Diagram of the p-eIF2α-Atf4 integrated stress response and the mTORC1-Atf4 anabolic response. Atf4 is primarily upregulated at the translational level during the integrated stress response but at the mRNA level during the anabolic response. (B) Gene Set Enrichment Analysis (GSEA) of p-eIF2α-Atf4 targets or mTORC1-Atf4 targets using the same RNA sequencing data as in Figure 3A. (C) Western blot analysis of indicated proteins in E18.5 dorsal cortical extracts of STD or LP embryos treated with Rapamycin or DMSO at E16.5 and E17.5. (D) Quantification the fold changes of Atf4 protein levels shown in (C) (n = 3 embryos from 3 dams per group). (E) *Atf4* mRNA expression levels in E18.5 dorsal cortex or liver from STD and LP embryos treated with Rapamycin (Rapa) or DMSO measured by RT-qPCR and normalized to β-actin (dorsal cortex: n = 4 embryos from 4 dams per group; liver: n = 3 animals from 3 dams per group). (F) Representative immunofluorescence staining for pHH3 (green) and DAPI (blue) in E18.5 dorsal cortices of STD and LP embryos treated with Rapamycin (Rapa) or DMSO. Scale bar, 50 μm. (G) Quantification of the numbers of apical mitoses (pHH3^+^ cells) in (F) (n = 8 - 15 animals from 4 dams per group). Data are presented as mean ± SEM. Two-way ANOVA with Šídák’s multiple comparison test were used. **p < 0.01; ***p < 0.001; ****p < 0.0001; ns, not significant. See also **Figure S3**.

#### Atf4 is required to spare upper-layer neurons and glial progenitors during FGR

For neural progenitors, the correlation between Atf4 expression and sustained proliferation during FGR prompted us to test whether this relationship is causal. *Atf4* was therefore knocked out in dorsal cortex using *Emx1-Cre* ^98,99^ from E10.5 onwards (*Emx1-Cre*; *Atf4^fl/fl^*) (**Figure S4A**). This early deletion of *Atf4* resulted, by E12.5, in widespread apoptosis of radial glia but not IPCs and a decrease in the mitotic index (**Figures S4B** - **S4F**). In line with this, the dorsal cortex of STD *Atf4* knock-out embryos is strongly reduced in size at E18.5 (**Figure S4G**). In contrast, later conditional knock-out of *Atf4* from E13.5 onwards using tamoxifen induction of *Sox2-Cre^ERT2^*, combined with an *EYFP* reporter, to mark radial glial lineages (*Sox2-CreER^T2^*; *Atf4^fl/fl^*; *R26R-EYFP*), did not induce apoptosis (**Figures S4H** and **S4I**). This later deletion of *Atf4* significantly blunted the LP but not the STD brain-to-body ratio without altering body weight, indicating a specific genetic requirement in neural progenitor lineages during FGR (**Figures 5A - 5C**). To identify the cellular basis for this FGR-specific *Atf4* requirement, we characterized the cellular compositions of EYFP^+^ progenitor lineages generated between E13.5 and E18.5. This showed that *Atf4* is necessary for the deceleration of RGC depletion, a hallmark of FGR during late stages of embryogenesis (**Figures 5D** and **5E**). In line with this, *Atf4* deletion after E13.5 led to a significant decrease in the fraction of RGCs and a concomitant moderate increase in the fraction of putative neurons (Pax6^-^Tbr2^-^ cells in the CP) in a strictly FGR-specific manner (**Figure 5F**). It also reduced the EYFP+ fraction of progenitors expressing mitotic (pHH3) and proliferative (Ki67) markers during FGR (**Figures 5G** – **5J).** Importantly with respect to the late-phase of neurogenesis, *Atf4* deletion strongly decreased the number of differentiated upper-layer neurons (Satb2^+^ EYFP^+^ cells) in the dorsal cortex, again only during FGR (**Figures 5K** and **5L)**. In terms of gliogenesis during FGR, *Atf4* deletion substantially decreased the EYFP^+^ fraction of MIPCs (Egfr^+^Olig2^+^ cells) in the dorsal cortex at E18.5 (**Figures S4K** and **S4L**). Atf4 is therefore required, specifically during FGR, not only to safeguard the production of late-born neurons but also glial progenitors. Together, the expression and phenotypic analyses thus far demonstrate that mTORC1-dependent induction of Atf4 is specific to brain sparing and plays a key role in sustaining cortical RGC self-renewal and neurogliogenesis.

**Figure 5.**
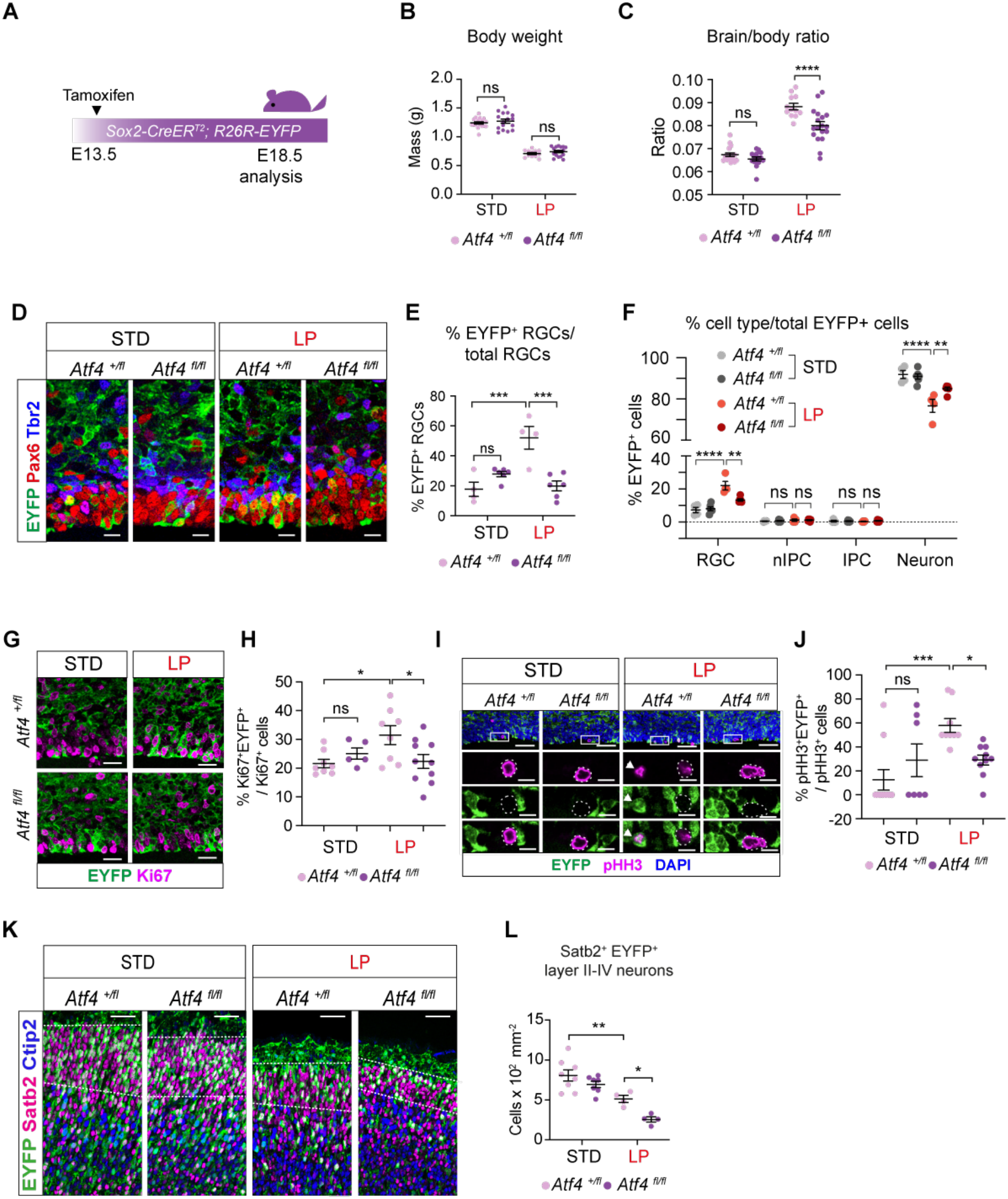
*Atf4* is required for RGC proliferation and neurogenesis during brain sparing. (A) Schematic of tamoxifen-induced conditional KO (cKO) of *Atf4* using *Sox2-CreER^T2^* with an EYFP reporter (Sox2-*CreER^T2^*;*Atf4^fl/fl^;R26R-EYFP*), abbreviated as *Atf4^flfl^*. The control genotype was *Sox2-CreER^T2^*;*Atf4^+/fl^;R26R-EYFP*, abbreviated as *Atf4^+/fl^*. (B and C) Body weight and brain-to-body ratio of *Atf4^flfl^* or *Atf4^+/fl^* embryos at E18.5 treated with STD or LP (n = 12 to 18 animals from 5 to 7 dams per group). Unprocessed data are provided in **Table S8**. (D) E18.5 *Atf4^flfl^* and *Atf4^+/fl^* dorsal cortices of STD and LP embryos labelled for EYFP (green), Pax6 (red) and Tbr2 (blue). Scale bar, 10 μm. (E) Quantification of the percentage of radial glia that are EYFP^+^ at E18.5 in the indicated groups in (D) (n = 4 to 6 animals from 2 to 3 dams per group). (F) Quantification of the percentages of the indicated cell types in the EYFP^+^ cell population in (D) (n = 4 to 6 animals from 2 to 3 dams per group). (G) Representative immunofluorescence staining for EYFP (green) and Ki67 (magenta) in *Atf4^flfl^* and *Atf4^+/fl^* dorsal cortices of STD and LP embryos at E18.5. Scale bar, 20 μm. (H) Quantification of the percentage of Ki67^+^ cells that are EYFP^+^ in (G) (n = 5 to 10 animals from 4 to 5 dams per group). (I) Representative immunofluorescence staining for EYFP (green), pHH3 (magenta) and DAPI (blue) in *Atf4^flfl^* and *Atf4^+/fl^* dorsal cortices of STD and LP embryos at E18.5. Scale bar represents 50 μm for overviews (top panel) and 10 μm for zoomed images (lower panels). (J) Quantification of the percentage of pHH3^+^ cells that are EYFP^+^ in (I) (n = 7 to 10 animals from 4 to 5 dams). (K) Representative immunofluorescence staining for EYFP (green), Satb2 (magenta) and Ctip2 (blue) in *Atf4^flfl^* and *Atf4^+/fl^* dorsal cortices of STD and LP embryos at E18.5. Scale bar, 50 μm. (L) Quantification of the number of layer II-IV EYFP^+^Satb2^+^ neurons from (K) (n = 4 to 7 animals from 2 to 3 dams per group). Data are presented as mean ± SEM. For all quantifications, two-way ANOVA with Šídák’s multiple comparison test was used. *p < 0.05; **p < 0.01; ***p < 0.001; ****p < 0.0001; ns, not significant. See also **Figure S4**.

### Constitutive Atf4 expression promotes radial glial self-renewal and inhibits differentiation

To gain further insights into how Atf4 promotes brain sparing, it was constitutively co-expressed with GFP, from E15.5 onwards, throughout cortical radial glial lineages via *in utero* electroporation (IUE) of STD embryos (**Figures S5A** and **S5B**). This genetic manipulation mimics the induction of *Atf4* mRNA in radial glia during FGR but it also leads to strong ectopic expression in neurons, which would not normally occur in LP embryos. We found that Atf4 overexpression markedly alters the distribution of GFP^+^ cells within radial glial lineages generated between E15.5 and E18.5 (**Figures 6A** and **6B**). Hence, the percentage of GFP^+^ cells was increased in the ventricular and subventricular zones but decreased in the cortical plate (**Figure 6B**). This redistribution corresponded to a change in the proportions of cell-types within the GFP^+^ population such that radial glia, newborn IPCs and IPCs increased at the expense of neurons (**Figure 6C**). A similar increase in radial glia at the expense of neurons was also observed following shorter-term Atf4 overexpression for only 24 hours (**Figures S5C** and **S5D**). Consistent with this, EdU pulse labelling and the Ki67 proliferative marker showed that Atf4 overexpression increased the proportions of GFP marked cells proliferating at E17.5 and/or E18.5 at the expense of those that were non-proliferative (**Figures 6D** and **6E**). A previous study showed that overexpression of a stabilized mutant Atf4 protein from E11.5 to E13.5 induced early G1 cell cycle arrest of cortical progenitors ^90^. However, wildtype Atf4 overexpression from E15.5 onwards did not increase the percentage of proliferating cells exiting the cell cycle and, if anything, slightly decreased it between E17.5 and E18.5 although this was not statistically significant (**Figure 6F**). Together, these experiments show that a constitutively high level of *Atf4* expression throughout neural stem cell lineages promotes the self-renewal of radial glia and inhibits their differentiation.

**Figure 6.**
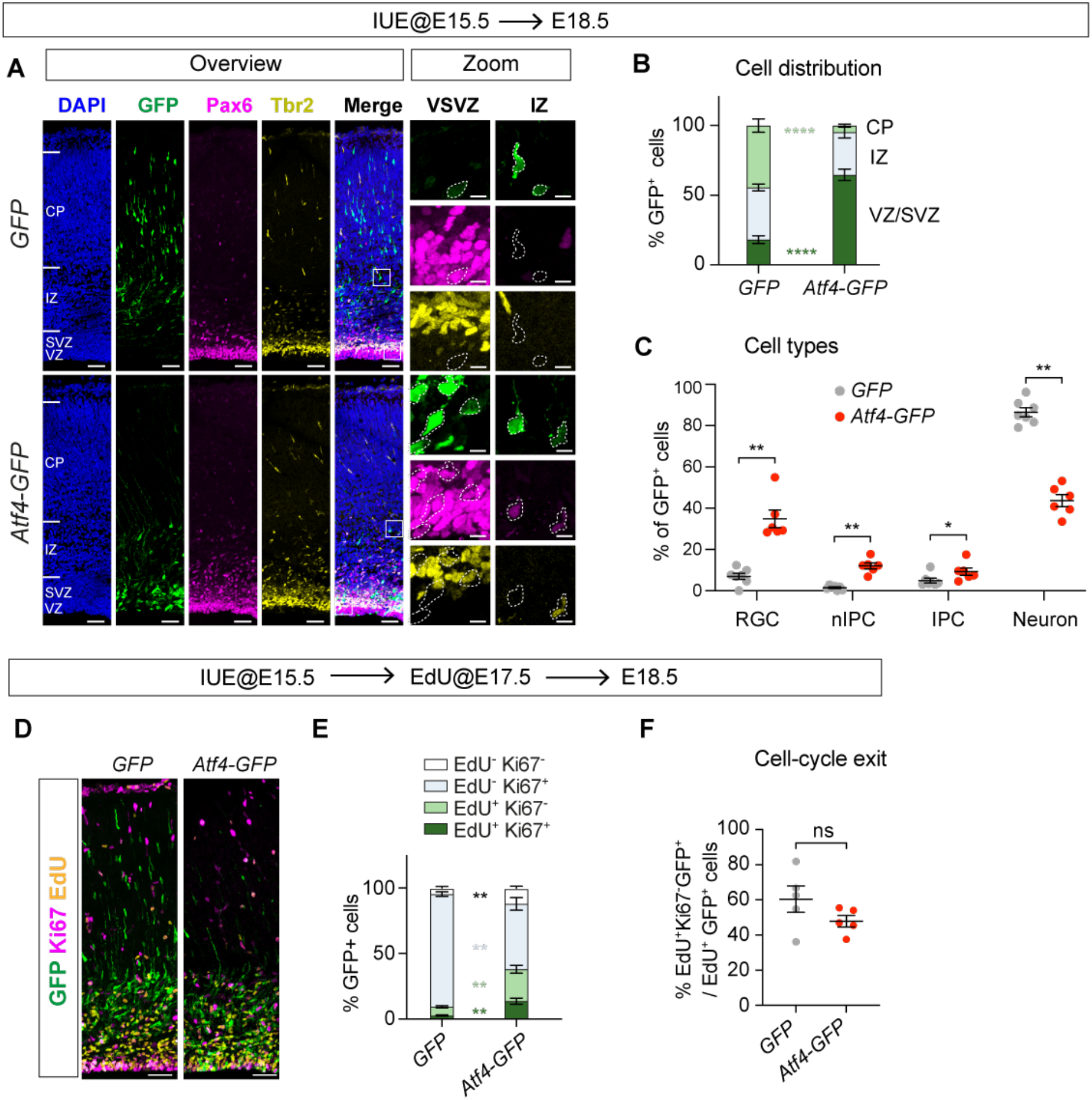
Constitutive *Atf4* expression throughout RGC lineages boosts the stem cell pool and inhibits neurogenesis. (A) E18.5 dorsal cortices electroporated with *GFP* or *Atf4-GFP* plasmids at E15.5 and labelled for GFP (green), Pax6 (magenta), Tbr2 (yellow) and DAPI (blue). Scale bar represents 50 μm for overview images and 10 μm for zoomed images. (B) Quantification of the percentages of GFP^+^ cells located in the VZ/SVZ, IZ or CP in (A) (n = 6 animals from 2 – 3 dams per group). (C) Quantification of the percentages of each indicated cell type within the GFP^+^ cell population in (A) (n = 6 animals from 2 – 3 dams per group). (D) E18.5 dorsal cortices electroporated with *GFP* or *Atf4-GFP* plasmids at E15.5, pulse labelled with EdU at E17.5 and labelled at E18.5 for GFP (green), Ki67 (magenta) and EdU (yellow). Scale bar, 50 μm (E) Quantification of the percentages of each indicated cell population within the GFP^+^ cells in (D) (n = 5 animals from 2 to 3 dams per group). (F) Quantification of the percentages of cells exiting the cell cycle, calculated as EdU^+^Ki67^-^GFP^+^/EdU^+^GFP^+^ cells in (D) (n = 5 animals from 2 to 3 dams per group). Data are presented as mean ± SEM. Unpaired two-tailed Student’s *t* test was used. *p < 0.05; **p < 0.01; ****p < 0.0001; ns, not significant. See also **Figure S5**.

### Atf4 regulates brain sparing via the Ddr2 receptor tyrosine kinase

We next determined the mechanism downstream of Atf4 that regulates radial glial proliferation and neurogenesis during brain sparing. Two of the phosphoproteins that are most upregulated in the dorsal cortex during FGR are eukaryotic translation initiation factor 4E-binding protein 1 (4E-BP1) and Discoidin Domain Receptor Tyrosine Kinase 2 (Ddr2) (**Figure 3C**). 4E-BP1 is strongly induced in the dorsal cortex during FGR, especially in the ventricular, subventricular and intermediate zones (**Figures 4C** and **S6A**). However, *Emx1-Cre* mediated knockout of *Eif4ebp1*, the gene encoding 4E-BP1, did not significantly alter the brain to body ratio nor the mitotic index of neural progenitors in the dorsal cortex of control or FGR embryos (**Figures S6A** - **S6C**). Although Atf4 is necessary and sufficient for 4E-BP1 upregulation within this dorsal cortical domain during FGR (**Figures S6D** and **S6E**), 4E-BP1 does not appear to be required for brain sparing.

Discoidin Domain Receptor Tyrosine Kinase 2 (Ddr2) is known to be involved in bone growth and cancer progression but, as yet, it has no known roles in the embryonic brain ^80,100,101^. We observed that Ddr2, like Atf4, is substantially upregulated after E14.5 in the dorsal cortex of FGR but not control embryos (**Figures 7A** - **7B**). In this brain sparing context, Ddr2 protein is strongly expressed in RGCs, along their radial fibers and endfeet, marked with brain lipid-binding protein (Blbp) (**Figure 7B**). Importantly, *Atf4* deletion abrogates Ddr2 expression in radial glia during FGR (**Figure S6F**). Conversely, Atf4 overexpression in STD embryos induces Ddr2 expression in radial glia (**Figure S6G**). These findings clearly demonstrate that Atf4 is both necessary and sufficient for Ddr2 expression in radial glia during brain sparing.

**Figure 7.**
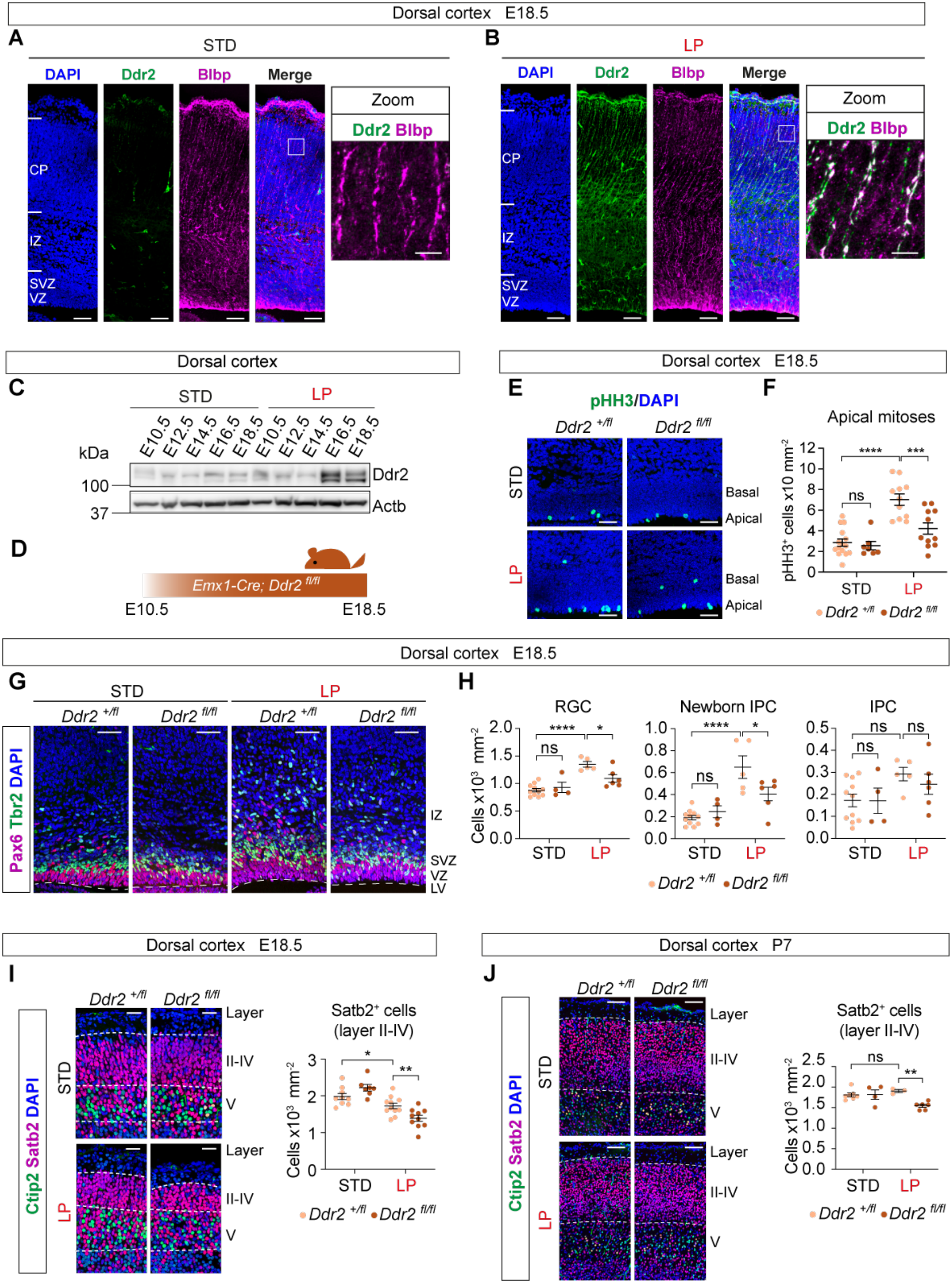
Ddr2 sustains RGC proliferation and neurogenesis during brain sparing. (A and B) Representative immunofluorescence staining for Ddr2 (green), Blbp (magenta) and DAPI (blue) in E18.5 dorsal cortices of STD and LP embryos. Scale bar, 50 μm for overview images and 10 μm for zoomed images. (C) Representative western blot images of time course of Ddr2 expression from E10.5 to E18.5 in protein extracts from STD and LP dorsal cortices. (D) Conditional knock-out of Ddr2 using *Emx1-Cre* (*Emx1-Cre;Ddr2^fl/fl^*) abbreviated to *Ddr2^fl/fl^*. The control genotype is *Emx1-Cre;Ddr2^+/fl^*, abbreviated to *Ddr2^+/fl^*. (E) Representative immunofluorescence staining for pHH3 (green) and DAPI (blue) in *Ddr2^+/fl^* and *Ddr2^fl/fl^* dorsal cortices of STD and LP embryos at E18.5. Scale bar, 50 μm. (F) Quantification of the numbers of pHH3^+^ apical mitotic cells shown in (E) (n = 7 to 15 animals from 4 to 6 dams per group). (G) Representative immunofluorescence staining for Pax6 (magenta), Tbr2 (green) and DAPI (blue) in *Ddr2^+/fl^* and *Ddr2^fl/fl^* dorsal cortices of STD and LP embryos at E18.5. Scale bar, 50 μm. (H) Quantification of the numbers of RGC (Pax6^+^Tbr2^-^), newborn IPC (Pax6^+^Tbr2^-^) and IPC (Pax6^-^Tbr2^+^) from (G) (n = 4 to 11 animals from 3 to 4 dams per group). (I) Embryonic *Ddr2^+/fl^* or *Ddr2^fl/fl^* dorsal cortices of STD or LP embryos at E18.5 labelled for Ctip2 (green), Satb2 (magenta) and DAPI (blue) with corresponding quantifications of layer II-IV Satb2^+^ neurons (n = 7 to 11 animals from 4 to 7 dams per group). Scale bar, 50 μm. (J) Juvenile *Ddr2^+/fl^* or *Ddr2^fl/fl^* dorsal cortices of STD or LP neonates at P7 labelled for Ctip2 (green), Satb2 (magenta) and DAPI (blue) with corresponding quantifications of layer II-IV Satb2^+^ neurons (n = 3 to 7 animals per group). Scale bar, 100 μm. Data are presented as mean ± SEM. Two-way ANOVA with Šídák’s multiple comparison test was used. *p < 0.05; **p < 0.01; ***p < 0.001; ****p < 0.0001; ns, not significant. See also **Figure S6** and **S7**.

To determine the function of *Ddr2* in radial glia, a conditional allele ^102^ was deleted from the dorsal cortex via *Emx1-Cre* (**Figures 7D** and **S7A**). Similar to late deletion of *Atf4*, loss of *Ddr2* significantly decreased RGC mitoses at E18.5 in an FGR specific manner (**Figures 7E** and **7F**). It also significantly reduced the numbers of RGCs and newborn IPCs but not IPCs, specifically during FGR (**Figures 7G** and **7H**). Concomitantly, *Ddr2* deletion substantially reduced the numbers of upper layer neurons (Satb2^+^ layer II-IV cells) generated during FGR by E18.5 (**Figures 7I**). Importantly, conditional knockout of *Ddr2* from radial glial lineages also prevented postnatal recovery, at P7, of upper-layer neuronal numbers following FGR (**Figure 7J**). Constitutive expression of Ddr2 in radial glial lineages, as with Atf4, altered the distribution of cells generated between E15.5 and E18.5, significantly increasing the percentage in the ventricular and subventricular zone at the expense of those in the cortical plate (**Figures S7B**, **8A** and **8B**). Again, like Atf4, constitutive high expression of Ddr2 also increased the percentage of RGCs and newborn IPCs at the expense of neurons (**Figure 8C**). This correlated with increased cell proliferation, with no significant change in the percentage of cells undergoing cycle exit between E17.5 and E18.5 (**Figures S7C** and **S7D**). The loss and gain of function experiments together demonstrate that, like Atf4, Ddr2 functions specifically during FGR to promote RGC self-renewal and to sustain neurogenesis.

**Figure 8.**
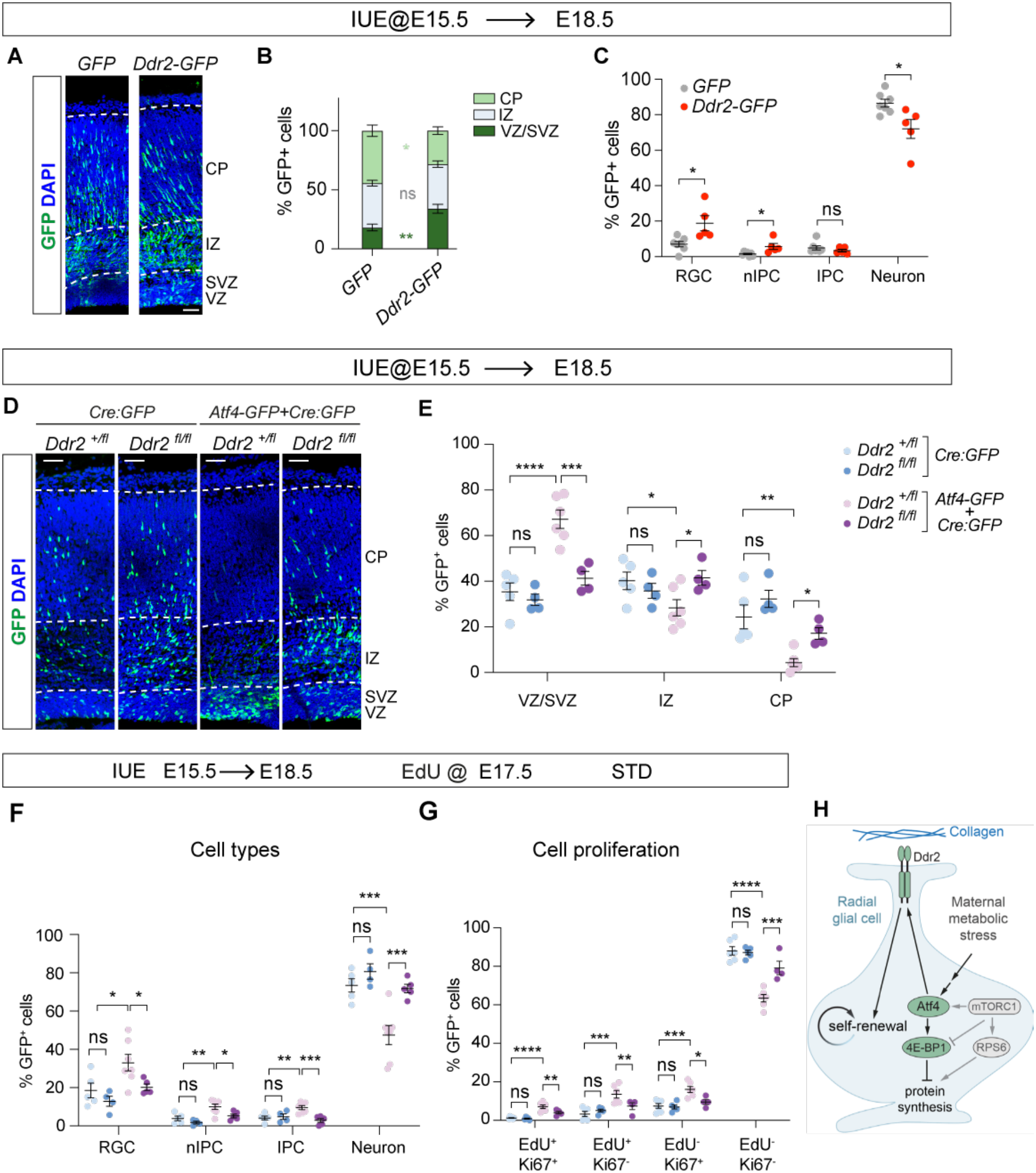
Atf4 regulates RGC proliferation and neurogenesis via Ddr2. (A) Dorsal cortices from STD embryos electroporated with plasmids expressing GFP or Ddr2-GFP, labelled at E18.5 for GFP (green) and DAPI (blue). Scale bar, 50 μm. (B) Quantification of the percentages of GFP^+^ cells located in the VZ/SVZ, IZ and CP regions in (A) (n = 5 to 7 animals per group). (C) Quantification of the percentages of the indicated cell types within the GFP^+^ cell population (n = 5 to 7 animals per group). Representative images are shown in Figure S7E. (D) Dorsal cortices from *Ddr2^+/fl^* and *Ddr2^fl/fl^* STD embryos electroporated with plasmids expressing Cre:GFP or Cre:GFP and Atf4-GFP and labelled at E18.5 for GFP (green) and DAPI (blue). Dashed lines delineate the VZ/SVZ, IZ and CP regions. Scale bar, 50 μm. (E) Quantification of the percentages of GFP^+^ cells located in the VZ/SVZ, IZ and CP regions in (D) (n = 4 - 6 animals per group). (F) Percentages of each of the indicated cell types within the GFP^+^ cell population in the dorsal cortex of E18.5 embryos with *Ddr2^+/fl^* or *Ddr2^fl/fl^* genotypes electroporated at E15.5 with *Cre:GFP* or both *Atf4-GFP* and *Cre:GFP* expressing plasmids. (n = 4 - 6 animals per group). (G) Percentages of GFP^+^ cells co-expressing EdU and/or Ki67 in the dorsal cortex of E18.5 embryos with *Ddr2^+/fl^* or *Ddr2^fl/fl^* genotypes electroporated at E15.5 with *Cre:GFP* or both *Atf4-GFP* and *Cre:GFP* expressing plasmids and treated with EdU at E17.5 (n = 4 to 6 animals per group). (H) Allostatic radial glial model for brain sparing. Collagens are known Ddr2 ligands in other cellular contexts and their strong expression in the marginal zone is in proximity to Ddr2 expression in radial glial fibers and endfeet. Arrows denote genetic interactions, Atf4 targets other than Ddr2 may contribute, and the requirement for mTORC1 activity may be in radial glia or in other cell types or tissues. Data are presented as mean ± SEM. For (B) and (C), unpaired two-tailed Student’s *t* tests were used. For (E - G), two-way ANOVA with Šídák’s multiple comparison test was used. *p < 0.05; **p < 0.01; ***p < 0.001; ****p < 0.0001; ns, not significant.

We then determined whether Atf4 functions through Ddr2 during RGC proliferation and differentiation using a genetic epistasis test. Cre recombinase and/or Atf4 with a GFP reporter were co-expressed from E15.5 to E18.5 via *in utero* electroporation in STD embryos carrying the *Ddr2* floxed allele (**Figure 8D)**. This revealed that *Ddr2* is required for the ability of constitutive Atf4 to increase the proportion of cells in the ventricular and subventricular zone at the expense of those in the cortical plate (**Figure 8E**). Likewise, *Ddr2* is also necessary for constitutive *Atf4* expression to upregulate cell proliferation as well as to favor RGC self-renewal over neuronal differentiation (**Figures 8E**-**8G** and **S7E**). This indicates that *Ddr2* loss-of-function is epistatic to *Atf4* overexpression in radial glial lineages. Together with the finding that Atf4 is required for Ddr2 expression during FGR, this clearly demonstrates that Ddr2 acts downstream of Atf4 in the self-renewal and differentiation of radial glia during brain sparing.

To broaden our findings to another FGR model, we used maternal hypoxic exposure from E13.5 onwards ^47,48^ (**Figure S8A**). This mimics the low oxygen tension known to occur during human FGR that is associated with excessive placental vascular resistance, which can be caused by preeclampsia, placental insufficiency, or chorioamnionitis^103^. We observed that body weights at E18.5 were decreased by ∼20% in the hypoxia model, less than the ∼34% reduction seen with the LP model (**Figure S8B)**. In line with this, average brain and liver weights are decreased by 7% and 28% respectively in the hypoxic model, versus ∼16% and ∼52% in the LP model (**Figures S8C-S8D**). Accordingly, in the hypoxic model gives an increase in the brain-body and a decrease in the liver-body ratio at E18.5 (**Figures S8E-S8F**). Hence, the hypoxia model produces brain sparing and organ allometries resembling those of the LP model, albeit less pronounced. Again like LP, hypoxia significantly enlarged the RGC and newborn IPC pools, as well as significantly increasing mitoses at E18.5 (**Figures S8G-S8J**). MIPC quantifications also indicated that hypoxia results in less precursors with gliogenic potential by E18.5, as does LP (**Figures S8K** and **S8L**). Importantly, as with malnutrition, hypoxia not only upregulates both *Atf4* and *Ddr2* at the mRNA level in the dorsal cortex but it also induces Ddr2 protein expression in radial glial fibres (**Figures S8M-S8O**). These findings demonstrate that cellular and molecular hallmarks of brain sparing are shared between the maternal hypoxia and malnutrition models. They also strongly suggest that different drivers of FGR converge on Atf4-Ddr2 signaling as a final common pathway for brain sparing.

## Discussion

This study reveals how the developing brain is selectively spared during fetal growth restriction (FGR). It identifies the first stem cell mechanism, to our knowledge, for mammalian brain sparing. A key finding is that neural stem cells adapt to maternal malnutrition or hypoxia by inducing expression of a common signaling pathway dedicated to preserving their activity during brain sparing. More specifically, Atf4-Ddr2 signaling in radial glia functions to stimulate stem cell self-renewal and to sustain neurogliogenesis during brain sparing. We now discuss how radial glia adapt to maternal metabolic stress and how they integrate Atf4-Ddr2 signaling with mTORC1 signaling during this process. We also consider parallels between the pro-proliferative roles of Atf4 and Ddr2 in radial glia and in other biological contexts such as cancer.

### Radial glia adjust the pace of neurogliogenesis to nutrient and oxygen supplies

Embryonic body growth in both the protein malnutrition and hypoxic models of FGR is substantially decreased. In the malnutrition model, we showed that this begins after E14.5 and becomes apparent as an elevated brain-to-body weight ratio that temporally correlates with, and requires, *Atf4-Ddr2* induction in radial glia. In this context, the Atf4-Ddr2 pathway safeguards late neurogenesis and subsequent gliogenesis, but it is not 100% efficient. Hence, the tempo of neurogliogenesis is moderately slowed at late embryonic stages such that, by E18.5, there are fewer layer II-IV neurons and glial-neuronal progenitors. Remarkably, however, these cellular deficits can be permanently rescued within a week of postnatal development by switching to a maternal standard protein diet. Given that this dietary swap is also essential for continued neonatal survival, we cannot distinguish whether it plays a direct or indirect role in postnatal catch-up neurogliogenesis. Either way, *Ddr2* is essential in radial glial lineages for postnatal catch up of upper-layer neurons and gliogenic MIPCs. This function is fulfilled via an increase in the embryonic pool size of self-renewing radial glia and an extension of the time window during which they differentiation into late-born cell types. The findings in our study therefore reveal that embryonic radial glia are plastic, adapting the pace of neurogliogenesis in line with the availability of maternal nutrients and oxygen. This adds the extrinsic factor of maternal metabolic stress to the cell-intrinsic elements previously implicated in the tempos of neurogenesis and neuronal maturation ^104,105^.

### Induction of Atf4-Ddr2 signaling in radial glia promotes brain sparing

In response to a maternal low-protein diet or hypoxia, radial glia induce Atf4 at the mRNA level. Atf4 then activates a transcriptional program for brain sparing that includes the receptor tyrosine kinase *Ddr2* and, in the case of the low-protein model, also the translation inhibitor *Eif4ebp1*. Interestingly, in other biological contexts, both genes are thought to be direct transcriptional targets of Atf4 ^80,97,106^. Comparisons of the brain sparing transcriptional program with previously described Atf4 responses in cultured cells indicate a closer resemblance to an mTORC1 anabolic response ^85^ than to the UPR^ER^ or the ISR. Nevertheless, it is likely that anabolic, UPR^ER^ and ISR responses are each variable according to biological context. For example, it was recently reported that two different severities of glucose withdrawal each elicited a molecularly distinct ISR within the same cell type ^107^.

The Atf4 brain sparing program adapts radial glial properties to metabolic stress and it is only deployed during such stress, thus defining it as an allostatic not a strictly homeostatic mechanism ^108–110^. An allostatic radial glial model for brain sparing (**Figure 8H**) is supported by five key lines of mechanistic evidence in our study. First, maternal malnutrition or hypoxia induce Atf4 and Ddr2 expression in radial glia. Second, Atf4 is necessary and sufficient for Ddr2 upregulation in radial glia during brain sparing. Third, Ddr2 is strongly expressed in the fibers and endfeet of radial glia, and epistasis tests show it functions downstream of Atf4 in self-renewal and neurogliogenesis. Fourth, mTORC1 is essential for the induction of Atf4 mRNA during brain sparing but it is also constitutively required for protein synthesis via regulation of RPS6 and 4E-BP1. And fifth, even though the translational inhibitor 4E-BP1 is upregulated by Atf4, concomitant phosphorylation by mTORC1 is predicted to attenuate its activity. This may account for our finding that *Eif4ebp1* deletion from radial glial lineages has little or no effect on cortical mitoses or on the brain-to-body ratio.

Atf4-Ddr2 signaling provides the brain with a growth advantage over other developing tissues during metabolic stress. At least part of this brain-specific anabolic response is likely to involve FGR-upregulated Atf4 targets with roles in amino-acid biosynthesis and one-carbon metabolism.

It is not yet clear whether the Atf4-Ddr2 signaling module regulates anabolic responses in other metabolic stress contexts, but pro-proliferative roles for Atf4 and Ddr2 have been separately described. For example, in human glioma cells subject to glucose deprivation, *ATF4* sustains cell proliferation by switching from glycolysis to fructolysis ^111,112^. Human DDR2, is less well studied than its paralog DDR1 but it is also thought to play pro-proliferative as well as metastatic roles in several different cancers ^101^. In the context of human CNS development, *DDR2* may contribute to growth as genome-wide association meta-analyses show that total brain volume is significantly (*p* = 5.81 × 10^−7^) associated with an intragenic *DDR2* variant ^113^. Furthermore, several neurodegenerative diseases such as Alzheimer’s, Parkinson’s and progressive supranuclear palsy are reported to show elevated *DDR2* expression ^114,115^. *DDR2* is also strongly upregulated in neural progenitors derived from human induced pluripotent stem cells that are hemizygous for chromodomain helicase DNA binding protein 8 (CHD8), a major genetic risk factor for autism spectrum disorders ^116^.

## Limitations of the Study

This study combined loss- and gain-of-function experiments with expression analyses and epistasis tests to identify a clear brain sparing role for Atf4 and Ddr2 in radial glia during FGR. Nevertheless, when FGR is severe and early onset it tends to present as symmetric rather than asymmetric, indicating the absence of an elevated head-to-body ratio ^103^. Therefore, as with many other stress protective mechanisms, the radial glial brain sparing mechanism may have its limits. We focused on Ddr2 regulation of cell proliferation but, in other contexts, this receptor tyrosine kinase can also modulate cell adhesion, migration and differentiation ^117^ and these could also be relevant in radial glial lineages. Ddr2 is capable of activating several different signal transduction pathways ^118–121^ and additional studies will be necessary to define which of these are relevant for radial glial self-renewal and neurogliogenesis. It will also be interesting, if challenging, in future to identify the relevant ligand(s) for Ddr2 in radial glia. Collagens are strong candidate ligands and, in this regard, it is intriguing that several are known to be expressed in the extracellular matrix of the marginal zone, in close proximity to the Ddr2 expressing endfeet of radial glia ^122–126^.

## RESOURCE AVAILABILITY

### Lead contact

Requests for further information and resources should be directed to and will be fulfilled by the lead contact, Alex Gould.

### Materials availability

Plasmids, mouse strains and all reagents generated in this study will be made available on request, but we require a completed materials transfer agreement.

### Data and code availability

- Bulk RNA sequencing data have been deposited at GEO as **GSE319146** and are publicly available as of the date of publication.
- Proteomics data have been deposited at ProteomeXchange Consortium via PRIDE as **PXD074436** and are publicly available as of the date of publication.
- GC-MS metabolomics data have been deposited at MetaboLights as **MTBLS13879** and are publicly available as of the date of publication.
- Microscopy data reported in this paper will be shared by the lead contact upon request.
- Scripts for automated cellular analyses of confocal microscopy images using Fiji are publicly available at: https://github.com/CamilleCharoy/Ying_GouldLab/tree/main
- Any additional information required to reanalyze the data reported in this paper is available from the lead contact upon request.

## Acknowledgements

We thank Connie Cepko, Nic Tapon and Petr Znamenskiy for providing mouse lines and electroporation plasmids. We also thank Andrew Bailey and Clare Newell for advice and technical assistance, Simeon Mihaylov and Sila Ultanir for advice on proteomics and the Crick BRF, especially Saidu Sesay, James Sritharan, Rekha Subramaniam, Sophie Wood and Caroline Zverev for technical assistance. We are grateful to the following Crick Science Technology Platforms - Genomics, Proteomics, Metabolomics, Advanced Microscopy, Experimental Histopathology, Cell Science and Bioinformatics & Biostatistics. We thank Kurt Anderson, Elizabeth Clayton, James Ellis, James MacRae, Mary Green, Lucy Meader, Emma Nye and Mark Skehel for advice and technical support, and James Briscoe, François Guillemot and the Gould lab for critical reading of the manuscript. This work was supported by funding to A.P.G from the Francis Crick Institute, which receives its core funding from Cancer Research UK (FC001088), and the Wellcome Trust (FC001088). It was also supported by an Investigator Award to A.P.G. from the Wellcome Trust (104566), a Sir Henry Wellcome postdoctoral fellowship to Y.Z. (218662) and a Wellcome Early Career Award to T. M. (300952). P.V was supported by the European Research Council (Neurotempo), the FWO, the human brain evolution initiative of the Nomis Foundation and C1 KU Leuven.

## Author contributions

Conceptualization, Y.Z, P.S. and A.P.G.; Methodology, Y.Z., P.S., T.M., R.I., M.B., S.B., C.C., A.A.C., and A.Z.; Investigation and formal analysis, Y.Z., P.S., M.B., S.B., and C.C.; Writing—original draft, Y.Z and A.P.G.; Writing—review & editing, Y.Z., P.S., R.I, A.A.C., A.Z., A.N.S.-P., P.V., and A.P.G.; Funding Acquisition, Y.Z., T.M., P.V and A.P.G; Supervision, Y.Z., A.N.S-P and A.P.G.

## Declaration of generative AI and AI-assisted technologies

The authors declare no AI or AI-assisted technologies were involved in this study.

## Methods

### KEY RESOURCES TABLE

### RESOURCE AVAILABILITY

#### Lead contact

Further information and requests for resources and reagents should be directed to and will be fulfilled by the lead contact, Alex Gould.

### METHOD DETAILS

#### Animal procedures, diets and strains

All animal procedures were performed according to Institutional and UK Animal (Scientific Procedures) Act 1986 (Project License PP4235771 or PP5762501) and in accordance with institutional welfare guidelines and local ethical committees. All results are reported in line with ARRIVE 2.0 guidelines ^127^. Mice that were housed at the Francis Crick Institute (PP4235771) were with a 12:12 light-dark cycle in the same temperature-controlled room at 22°C with a 51% humidity Food and water provided *ad libitum*. Wild type (*WT*) animals with C57BL6/J or FVB/NJ background were originally purchased from The Jackson Laboratory (#000664 and #001800, respectively) and bred in house. Mice carrying the *Atf4^fl^* allele ^99^ (Jackson Laboratory #033380) or the *Ddr2^fl^* allele ^102^ (Jackson Laboratory #031915) or *Eif4ebp1^fl/fl^* alleles (GemPharmatech, T052151) were crossed with *Sox2-Cre^ERT2^*; *R26R-EYFP* mice ^128,129^ and/or *Emx1-Cre* ^98^ mice. The maternal low-protein (LP) dietary model used in this study was as previously described ^38^. In brief, females were randomly assigned on the day of plugging (E0.5) to either a 4% protein (LP) diet (Envigo, TD.180031) or to standard chow (STD) containing 19% protein (Envigo, 2018S). For postnatal stages, C57BL6/J pups were cross-fostered with CD1 dams (Charles River, #022) fed STD on the day after birth, and each litter was standardized to 8 pups ^130^. The model for hypoxic exposure during gestation was set up at the University of Cambridge (PP5762501) as described ^47,48^. Briefly, C57BL6/J dams supplied with *ad libitum* water and food (SAFE® A30, Scientific Animal Food & Engineering) were randomly assigned to normoxia (21% O_2_) or hypoxia (10% O_2_) from E13.5 to E18.5 by placing their cages into an isolated PVC chamber (PFI Plastics Ltd, Milton Keynes, UK) in which the oxygen content was reduced by nitrogen displacement using a nitrogen generator (N2MID60; Domnick Hunter Ltd, Warwick, UK).

#### Developmental staging of late embryos

Physiological as opposed to chronological staging scored two different properties of late embryos: the skin permeability barrier and metacarpal ossification. The establishment of the skin barrier was determined using X-gal staining as described ^131,132^. Briefly, embryos were incubated at 37°C overnight in Phosphate Buffered Saline (PBS, pH 7.4) containing 1 mg/ml of X-gal (Thermo Fisher, R0404), 4 mM of potassium ferricyanide (Thermo Scientific, 10556412), 4 mM of potassium ferrocyanide (Thermo Scientific, 10566412) and 2 mM of magnesium chloride. Embryos were then washed in PBS and imaged on a stereomicroscope (Leica, MZ 16 F). The extent of metacarpal ossification was determined using alcian blue and alizarin red staining ^133,134^. Briefly, embryonic forelimbs were incubated in water for 30 seconds at 65°C to facilitate the removal of skin and most soft tissue. Dissected forelimb skeletons were fixed in 95% ethanol overnight followed by incubation with acetone overnight. Samples were then incubated with 0.3% alcian blue (Sigma-Aldrich, A5268) in ethanol overnight to stain cartilage. Samples were then washed in 70% ethanol and dehydrated in 95% ethanol overnight, followed by 1 h incubation with 1% potassium hydroxide. Samples were then stained with alizarin red (Sigma-Aldrich, A5533) for 4 hours in the dark, and excess stain washed away with a 1:1 mixture of glycerol and 1% potassium hydroxide. Stained skeletons were imaged in a SteReo Discovery V20 microscope (Zeiss).

#### Plasmid construction

Plasmids *pCAGIG-GFP* and *pCAG-Cre:GFP* were gifted from Connie Cepko (Addgene, #11159 and #13776 respectively) ^135^. Murine Atf4 Open Reading Frame (ORF) (NM_ 001287180) was excised from vector *pEX-Atf4* (GeneCopoeia, EX-Mm20335-M61) using restriction endonucleases EcoRI (NEB, R0101S) and NotI (R0189S) and purified with Monarch DNA Gel Extraction Kit (NEB, T1020) according to manufacturer’s protocols. Purified Atf4 ORF was cloned into *pCAGIG-GFP* plasmid between *EcoRI* and *NotI* restriction sites using Sticky-end Ligase (NEB, M0370S). Plasmid *pCAG-Ddr2-GFP* was designed and synthesized by Vectorbuilder by inserting murine Ddr2 ORF (NM_022563.2) into an in house *pCAG-EGFP* plasmid. Plasmids were transformed into competent cells (NEB, C2987H) and amplified via Maxi Prep according to the manufacturer’s protocol (Invitrogen, K2100). To validate that plasmids overexpress Atf4 or Ddr2 protein, they were transfected using Lipofectamine 3000 (Invitrogen) into HEK293 cells according to the manufacturer’s protocol and cultured in DMEM medium (Gibco, #31966021) supplemented with 10% fetal bovine serum (Gibco, A52094) and 1% Penicillin/Streptomycin (Invitrogen, #15140122) at 37°C, 5% CO_2_. Proteins were collected 48 h post transfection.

### *In Utero* Electroporation

*In Utero* Electroporation (IUE) were performed using aseptic technique on isoflurane/oxygen-anesthetized pregnant females at E15.5. Briefly, the dams were injected subcutaneously with 10 mg/kg Meloxicam and 0.1 mg/kg Buprenorphine for analgesia, and then the uterus exposed. A heat-pulled borosilicate glass capillary (Harvard Apparatus, 30-0016) was loaded with 1 µg/µl DNA containing 0.005% Fast Green (Sigma, F7258) and dispensed via a mouth pipette. Approximately 0.5 µl of the DNA /Fast Green solution was injected into the lateral ventricle. DNA was electroporated into radial glia in somatosensory region using tweezertrodes (BTX), and 5 square pulses at 45 V, 50 ms each with 950 ms intervals were delivered by a BTX ECM830 electroporator.

#### Reagent administration

To induce activation of CreER^T2^ recombinase, dams were oral gavaged with 30 mg/kg of Tamoxifen (Sigma, T5648) diluted in corn oil (Sigma, C8267) containing 5% Ethanol at E13.5. To label proliferating cells, dams were intraperitoneally injected with 50 mg/kg of EdU (Abcam, ab146186). The stage of EdU administration and incubation time is specified in the text and figures. To inhibit mTORC1 activation, dams were intraperitoneally injected with 10 mg/kg of Rapamycin (Cayman, CAY13346) at E16.5 and E17.5.

#### Embryo harvesting and frozen sections

To harvest embryos, dams were culled by cervical dislocation, and embryos were maintained on ice-cold phosphate-buffered saline (PBS) during dissection. Body and organ weights were obtained using a XB 120A analytical balance (Precisa UK). Tails were collected for genotyping by TransnetYX (USA). Tissue was fixed in cold 4% paraformaldehyde (PFA, Thermo Fisher, 28908) for 4 hours and then incubated with 15% sucrose/PBS solution at 4°C overnight, followed by 15% sucrose, 7.5% gelatine solution at 37°C for 2h. Tissue was embedded in gelatine/sucrose solution using dry ice-cold isopentane (Thermo Scientific, 126470010). Frozen sections were cut using a Leica cryostat (Germany) with 14 μm thickness and stored in −80°C until use.

#### Immunofluorescent staining

Frozen sections were rinsed with pre-warmed PBS to remove gelatine and then blocked with 0.25% Triton-X100/PBS containing 10% Fetal Bovine Serum (FBS) for 1h at room temperature. Primary and secondary antibodies were diluted with blocking solution. Sections were then incubated with primary antibodies at 4°C overnight, washed 3 x 5 min with 0.1% Tween-20/PBS, and then incubated with secondary antibodies for 2h at room temperature in the dark. Following 3 x 5 min washing with 0.1% Tween-20/PBS, sections were incubated with 0.2 μg/ml DAPI (ThermoFisher, D1306) in PBS at room temperature for 30 min. Then sections were briefly dried in the air and mounted in Vectashield mounting medium (Vector Laboratories, H-1000-10). EdU was detected using Click-iT^TM^ EdU Cell Proliferation Kit (ThermoFisher, C10337) according to manufacturer’s protocol. All antibodies used in this study are listed in the Key Resources Table.

#### RNAscope

*Atf4* RNA was visualized *in situ* using the RNAscope LS Multiplex Fluorescent Assay (Bio-Techne, #322800) automatically on a BOND RX Instrument (Leica Biosystems) following the manufacturer’s protocol. The *Atf4* probe was synthesized commercially (Bio-Techne, #405108).

#### Imaging acquisition and analysis

Bright field images were obtained in a SteReo Discovery V20 microscope (Zeiss). Confocal microscopy images were obtained with a 40x oil objective using a Leica Stellaris 8 (Leica Microsystems, Germany). Immunolabelling for Pax6, Tbr2, Tbr1, Ctip2, Satb2 and GFAP, are quantified automatically using Fiji with in-housed designed scripts (https://github.com/CamilleCharoy/Ying_GouldLab/tree/main). Briefly, a 200 μm wide column of embryonic dorsal cortex (or 400 μm for postnatal dorsal cortex) was selected and auto-thresholded (IsoData dark), and a median filter (radius 2) was applied before positive cells were segmented with StarDist ^136^. Cell position, size and mean fluorescent intensities were exported to Excel for cell counting or area coverage analysis using macros in Excel (https://github.com/CamilleCharoy/Ying_GouldLab). Cell numbers were then normalized with the area of the selected column. Immunolabelling for Olig2, Egfr, pHH3, EdU and GFP were quantified manually using Fiji.

#### Western blots

Dorsal cortex or liver tissue were snap frozen in liquid nitrogen immediately after dissection and stored in −80°C before use. Tissue was homogenized in ice-cold RIPA buffer (ThermoFisher, 89900) supplemented with Protease inhibitor (Roche, 11873580001), Phosphatase inhibitor cocktail (ThermoFisher, P0044), 10mM Glycerol 2-phosphate (Sigma, 50020), 5mM Sodium pyrophosphate (Sigma, S6422), 50 mM Sodium Fluoride (Sigma, 215309), 1 mM Sodium Vanadate (NEB, P0758S) and 500 nM Okadaic acid (FluoChem, M02211). Cell lysates were incubated on ice for 30 min and centrifuged at 14,000 x g for 15 min at 4°C to remove the debris. Protein concentration was quantified using bicinchoninic acid (BCA) assay (ThermoFisher, 23225). For gel electrophoresis, a precast polyacrylamide gel (ThermoFisher, NW04125BOX) was used. The same amount of protein (10 µg) from each sample was mixed with loading buffer (Invitrogen, NP0007) containing 50mM DTT (ThermoFisher, P2325) and boiled for 5 min before loading to the gel. Gel was running with MOPS SDS running buffer (Invitrogen, 0001) at 160 V for around 1h and transferred in pre-cold transfer buffer at 90 V for 2 h onto a polyvinylidene difluoride (PVDF) membrane (Bio-Rad, 10026933). PVDF membranes with proteins were blocked with 3% BSA/TBST solution for 30 min and then incubated with primary antibodies overnight at 4°C. Membranes were washed with Tris-buffered saline containing 0.1% Tween-20, and then incubated with horseradish peroxidase (HRP) conjugated secondary antibodies for 2h at room temperature, followed washing with TBST. Signal was detected using Amersham ImageQuant 800 (Cytiva) by chemiluminescence (Amersham ECL Prime Western Blotting Detection Kit, RPN2232). Western blot images were quantified using Fiji. A list of all antibodies used in this study is provided in the Key Resources Table.

#### ELISA

Blood samples were collected immediately after decapitation of embryos and left at room temperature for 30min to clot. Then blood samples were centrifuged for 5 min at 5000 x g at 4°C for twice to obtain the serum. Insulin, Igf1 and Igf2 concentrations were determined using Ultra Sensitive Mouse Insulin ELISA kit (Crystal Chem, CC-90080), Mouse Igf-1 ELISA kit (Invitrogen, EMIGF1) and Mouse Igf2 DuoSet ELISA kit (Bio-techne, DY792), respectively.

#### RNA extraction and RT-qPCR

Snap frozen tissue was homogenized in pre-cold TRIzol (Invitrogen, 15596026) and then mixed with chloroform (1/5 volume of TRIzol). This TRIzol/chloroform mixture was centrifuged at 16,000 x g for 15 min at 4°C, and the upper aqueous phase was transferred into a new Eppendorf tube. Equal volume of absolute ethanol was added and then transferred into a column from RNeasy Micro kit (Qiagen, 74004) for purification. RNA concentration was measured using Nanodrop 2000C (ThermoFiser), and cDNA was prepared using SuperScript kit (Invitrogen, 18090050). Quantitative PCR (qPCR) was performed with SYBR green master mix (Roche, 04707516001) on LightCycler 480 (Roche, Germany). Relative expression levels were normalized to *Actb* within samples and calculated using 2^-ΔΔCt^ method as previously described ^137^. Primers used in this study were listed in **Supplementary Table S4**.

#### Bulk RNA sequencing

RNA extraction has been mentioned above. RNA sequencing and analysis were performed by the Genomics platform at the Francis Crick Institute. Briefly, KAPA mRNA HyperPrep kit (Roche) were used for library preparation, followed by sequencing using HiSeq 4000 system (Illumina) with 100 single reads. RNA sequencing reads were trimmed with the ‘Trim Galore!’ utility version 0.4.2 (https://www.bioinformatics.babraham.ac.uk/projects/trim_galore/). Cleaned reads were aligned to the reference genome (Ensembl GRCm38release-89) using RSEM version 1.3.0 ^138^ in conjunction with STAR aligner version 2.5.2 ^139^. Differential gene expression was determined using the R-bioconductor package DESeq2 version 1.14.1^140^. Gene ontology analysis was performed using DAVID ^141^. Gene set enrichment analysis (GSEA) was conducted as described ^142^ with gene lists from a previous study ^85^. We utilized 127 p-eIF2α-Atf4 targets that increased upon tunicamycin treatment in wild-type but not ATF4 KO cells (p < 0.05 and log_2_ FC > 0.5) and 112 mTORC1-Atf4 targets increased with insulin in wild-type but not in ATF4 KO cells (p < 0.05) (**Supplementary Table S5**). The RNA sequencing data have been deposited to Gene Expression Omnibus (GEO) ^143,144^ with the study identifier GSE319146.

#### Proteomics and Phosphoproteomics

Liquid chromatography-tandem mass spectrometry (LC-MS/MS) was used to study the proteome and phosphoproteome of dorsal cortex from STD and LP fetuses. Dorsal cortices were dissected at E18.5 from 5 embryos per group, each from independent litters, and snap-frozen in liquid nitrogen before use. Sample preparation, data acquisition and LC-MS/MS analysis were described before ^145^. Briefly, samples were lysed with ice cold lysis buffer containing 8 M of Urea (Sigma, U4883), 50 mM of pH 8.0 HEPES, 1mM of pH 8.0 EDTA, 10 mM of glycerol 2-phosphate (Sigma, 50020), 5 mM of sodium pyrophosphate (Sigma, S6422), 50 mM of sodium fluoride (Sigma, 215309), 1 mM of sodium vanadate (NEB, P0758S), 1 mM of dithiothreitol (Thermo Fisher Scientific, P2325), 0.5 mM of Okadaic acid (FluoChem, M02211), protease inhibitor cocktail (Roche, 11873580001) and phosphatase inhibitor cocktail (Sigma, P0044). Lysis buffer was prepared with LC/MS grade water (Fisher, W6-212). Samples were alkylated with iodoacetamide and digested with a combination of trypsin and LysC overnight. Digests were purified using Nest Group C_18_ MacroSpin columns (SMMSS18V) and labelled with TMT10plex (Thermo Fisher Scientific, 90110) according to manufacturer’s instructions, Following clean up with C_18_ SepPak Vac 1cc 50mg bed volume (Waters) and confirmation of labelling efficiency, samples were mixed 1:1 ratio. Subsequently, the mix was subjected to High-Select Sequential enrichment of Metal Oxide Affinity Chromatography (SMOAC) to enrich phosphopeptides first with TiO_2_ column (Thermo Fisher Scientific, A32993) and then Fe-NTA column (Thermo Fisher Scientific, A32992) according to manufacturer’s instructions. Unbound materials from this step were used for total proteome analysis. Phosphoproteome (pooled TiO_2_ and Fe-NTA elution) and one tenth of total proteome samples were fractionated into 8 fractions using High pH Reverse Phase Fractionation kit (Thermo Fisher Scientific, 84868) following the manufacturer’s protocol. Fractions were dried and resuspended in 0.1% TFA, prior to reverse-phase chromatography on a RSLC nano U3000 (Thermo Fisher Scientific) and loading onto a Orbtrap Eclipsa Tribrid mass spectrometer (Thermo Fisher Scientific). Data acquisition was controlled by Xcalibur software. The instrument ran in data dependent acquisition mode using 180-minute HCD MS2 and MSA SPS MS3 acquisition methods as described elsewhere ^146^. Acquired data were then processed with MaxQuant v1.6 ^147^ and peptides were identified according to the Mus Musculus fasta file (Uniprot database). TMT-based quantification was performed using the built-in ‘reporter ion MS2 or MS3’ algorithm, with the reporter ion mass tolerance set to 0.003 Da. Carbamidomethylation of cysteine was set as a fixed modification, while variable modifications included methionine oxidation, protein N-terminal acetylation, deamidation (NQ), and phosphorylation (S, T, Y). Enzyme specificity was set to trypsin, allowing up to two missed cleavages. The precursor mass tolerance was set to 20 ppm for the first search and 4.5 ppm for the main search. The ‘match between runs’ option was enabled (time window 0.7 minutes) for fractionated samples. All datasets were filtered using posterior error probability (PEP) to achieve a 1% false discovery rate at the protein, peptide, and site levels.

Processed data were analyzed using Perseus v1.4.0.2 ^148^. Datasets were filtered to exclude contaminants, identifications derived from reverse decoy sequences and proteins only identified by site. TMT reporter intensity values were log₂ transformed, filtered by 10 valid values and normalized by median subtraction. Fold changes between conditions were then calculated and statistical analysis performed as describes in the results section. Volcano plots were generated using ggplot2 in R studio. The mass spectrometry proteomics data have been deposited to the ProteomeXchange Consortium (http://proteomecentral.proteomexchange.org) via the PRIDE partner repository^149^ with the dataset identifier PXD074436.

#### Metabolomics

Metabolite extraction was performed as previously reported with minor modifications ^150^. E18.5 dorsal cortex tissue was lyophilized overnight using a Freeze Dryer (FreeZone, Labconco). The dry weight of each sample was measured using an analytical balance (XB 120A, Precisa). Tissue was ground using a micropestle (Fisher Scientific, #13236679), and 400 μl of chloroform and 200 μl of methanol was added, followed by an hour incubation containing 3 x 8 min pulses of sonication in a water bath sonicator at 4°C. Samples were centrifuged at 18,000 *x* g for 10 min at 4°C, and the supernatant was transferred into a new Eppendorf tube, which was dried in a rotary vacuum centrifuge (RVC 2-33 CDplus, Christ) at 1000 rpm, 10 mbar vacuum and 40°C temperature. The tissue pellet remaining after initial centrifugation was resuspended with 400 μl methanol and 200 μl water, followed by incubation, sonication and centrifugation as described above. The supernatant from this second round of extraction was added to the tube containing the dried supernatant from the first round of extraction, 5 nmol nor-leucine per mg tissue (prepared in methanol) was added, and the samples were dried again in the rotary vacuum centrifuge as described above. Samples were resuspended in 50 μl chloroform, 150 μl methanol and 150 μl water, briefly vortexed, and centrifuged at 18,000 *x* g for 5 min at 4°C. One micromolar of polar (upper) phase was transferred to a glass vial insert containing 1 nmol scyllo-inositol (prepared in methanol) as an additional standard, and the samples were dried again in the rotary vacuum centrifuge as described above. Thirty micromolar of methanol was added to each insert and the samples dried in the Rotary Vacuum Centrifuge as described. This process was repeated for a total of 3 times, and then 20 μl freshly prepared methoxyamine (20 mg/ml in pyridine) (Sigma, #89803, Sigma #270970) was added to each insert using a glass positive displacement pipette, vortexed and incubated at room temperature overnight. Twenty microliters of fresh BSTFA and 1% TMCS reagent (Supelco, B-023) was added using a glass positive displacement pipette and the samples were incubated at room temperature for one hour before running on gas chromatography-mass spectrometry (GC-MS). Detailed GC-MS data acquisition and analysis have been described previously ^151^. In brief, GC-MS was using an Agilent 7890B-5977A GC-MS system in EI mode. Data was acquired and analyzed using MassHunter (Version 10.0, Agilent Technologies, Inc). Splitless injection of 1 μl per sample (injection temperature 270°C) onto a 30 m + 10 m × 0.25 mm DB-5MS + DG column (J&W, Agilent Technologies) was used, with helium as the carrier gas and the flow rate was 0.9 mL/min. The inlet temperature was 270°C. The initial oven temperature was 70°C (2 min), followed by temperature gradients to 295°C at 12.5°C/min, and from 295 to 320°C at 25°C/min with a hold time of 3 min. Sample running order was randomized using the MassHunter sample sequence randomizer.

Data analysis was performed using MassHunter Qualitative Analysis and MassHunter Quantitative Analysis (Version 10.0, Agilent Technologies). Peaks were normalized to the internal standard and absolute quantification performed in relation to the commercial standards in our in-house metabolite mix (**Supplementary Table S6**). The metabolomics data have been deposited to MetaboLights ^152^ repository with the study identifier MTBLS13879.

#### Statistical analysis

Statistical tests are specified in the figure legends. Two-way ANOVA with Šídák’s multiple comparison and unpaired two-tailed t-test were performed with GraphPad Prism version 9. Correlated data (multiple measurements per litter) were analyzed using a linear mixed-effects model (lme4, lmerTest and emmeans packages in R studio v4.5.2). Specifically, we used the lmer function to account for correlated structure of data as below (the response variable, Measurements (e.g. body weight, brain weight and liver weight etc); the fixed-effects, Treatment (e.g. LP vs STD); the random effect, Litter, which contains siblings, considering as correlated data). The codes used for linear mixed effects model in R studio are shown below:

*model <- lmer(Measurements ∼ Treatment + (1 | Litter), data = dataframe)*

*emm <- emmeans(model, ∼ Treatment)*

*pairs(emm, adjust = “none”)*

A *p* value of 0.05 was considered significant and significance levels of *p < 0.05, **p < 0.01, ***p < 0.001, and ****p<0.0001 are indicated in the figures.

## References

1. Blencowe, H., Krasevec, J., de Onis, M., Black, R.E., An, X., Stevens, G.A., Borghi, E., Hayashi, C., Estevez, D., Cegolon, L., et al. (2019). National, regional, and worldwide estimates of low birthweight in 2015, with trends from 2000: a systematic analysis. Lancet Glob Health 7, e849–e860. 10.1016/S2214-109X(18)30565-5.

2. Gordijn, S.J., Beune, I.M., Thilaganathan, B., Papageorghiou, A., Baschat, A.A., Baker, P.N., Silver, R.M., Wynia, K., and Ganzevoort, W. (2016). Consensus definition of fetal growth restriction: a Delphi procedure. Ultrasound Obstet Gynecol 48, 333–339. 10.1002/uog.15884.

3. Black, R.E., Victora, C.G., Walker, S.P., Bhutta, Z.A., Christian, P., de Onis, M., Ezzati, M., Grantham-McGregor, S., Katz, J., Martorell, R., et al. (2013). Maternal and child undernutrition and overweight in low-income and middle-income countries. Lancet 382, 427–451. 10.1016/S0140-6736(13)60937-X.

4. Victora, C.G., Christian, P., Vidaletti, L.P., Gatica-Dominguez, G., Menon, P., and Black, R.E. (2021). Revisiting maternal and child undernutrition in low-income and middle-income countries: variable progress towards an unfinished agenda. Lancet 397, 1388–1399. 10.1016/S0140-6736(21)00394-9.

5. Burton, G.J., and Jauniaux, E. (2018). Pathophysiology of placental-derived fetal growth restriction. Am J Obstet Gynecol 218, S745–S761. 10.1016/j.ajog.2017.11.577.

6. Gruenwald, P. (1963). Chronic Fetal Distress and Placental Insufficiency. Biol Neonat 5, 215–265. 10.1159/000239870.

7. Dobbing, J., and Sands, J. (1971). Vulnerability of developing brain. IX. The effect of nutritional growth retardation on the timing of the brain growth-spurt. Biol Neonate 19, 363–378. 10.1159/000240430.

8. Sharma, D., Farahbakhsh, N., Shastri, S., and Sharma, P. (2016). Intrauterine growth restriction - part 2. J Matern Fetal Neonatal Med 29, 4037–4048. 10.3109/14767058.2016.1154525.

9. Miller, S.L., Huppi, P.S., and Mallard, C. (2016). The consequences of fetal growth restriction on brain structure and neurodevelopmental outcome. J Physiol 594, 807–823. 10.1113/JP271402.

10. Antonow-Schlorke, I., Schwab, M., Cox, L.A., Li, C., Stuchlik, K., Witte, O.W., Nathanielsz, P.W., and McDonald, T.J. (2011). Vulnerability of the fetal primate brain to moderate reduction in maternal global nutrient availability. Proc Natl Acad Sci U S A 108, 3011–3016. 10.1073/pnas.1009838108.

11. Rock, C.R., White, T.A., Piscopo, B.R., Sutherland, A.E., Miller, S.L., Camm, E.J., and Allison, B.J. (2021). Cardiovascular and Cerebrovascular Implications of Growth Restriction: Mechanisms and Potential Treatments. Int J Mol Sci 22. 10.3390/ijms22147555.

12. Giussani, D.A. (2016). The fetal brain sparing response to hypoxia: physiological mechanisms. J Physiol 594, 1215–1230. 10.1113/JP271099.

13. Cahill, L.S., Hoggarth, J., Lerch, J.P., Seed, M., Macgowan, C.K., and Sled, J.G. (2019). Fetal brain sparing in a mouse model of chronic maternal hypoxia. J Cereb Blood Flow Metab 39, 1172–1184. 10.1177/0271678X17750324.

14. Thornburg, K.L. (1991). Fetal response to intrauterine stress. Ciba Found Symp 156, 17–29; discussion 29–37. 10.1002/9780470514047.ch3.

15. Giussani, D.A., Spencer, J.A., Moore, P.J., Bennet, L., and Hanson, M.A. (1993). Afferent and efferent components of the cardiovascular reflex responses to acute hypoxia in term fetal sheep. J Physiol 461, 431–449. 10.1113/jphysiol.1993.sp019521.

16. Chaker, Z., Makarouni, E., and Doetsch, F. (2024). The Organism as the Niche: Physiological States Crack the Code of Adult Neural Stem Cell Heterogeneity. Annu Rev Cell Dev Biol 40, 381–406. 10.1146/annurev-cellbio-120320-040213.

17. Gage, F.H., and Temple, S. (2013). Neural stem cells: generating and regenerating the brain. Neuron 80, 588–601. 10.1016/j.neuron.2013.10.037.

18. El-Danaf, R.N., Rajesh, R., and Desplan, C. (2023). Temporal regulation of neural diversity in Drosophila and vertebrates. Semin Cell Dev Biol 142, 13–22. 10.1016/j.semcdb.2022.05.011.

19. Paridaen, J.T., and Huttner, W.B. (2014). Neurogenesis during development of the vertebrate central nervous system. EMBO Rep 15, 351–364. 10.1002/embr.201438447.

20. Gotz, M., and Huttner, W.B. (2005). The cell biology of neurogenesis. Nat Rev Mol Cell Biol 6, 777–788. 10.1038/nrm1739.

21. Taverna, E., Gotz, M., and Huttner, W.B. (2014). The cell biology of neurogenesis: toward an understanding of the development and evolution of the neocortex. Annu Rev Cell Dev Biol 30, 465–502. 10.1146/annurev-cellbio-101011-155801.

22. Pollen, A.A., Nowakowski, T.J., Chen, J., Retallack, H., Sandoval-Espinosa, C., Nicholas, C.R., Shuga, J., Liu, S.J., Oldham, M.C., Diaz, A., et al. (2015). Molecular identity of human outer radial glia during cortical development. Cell 163, 55–67. 10.1016/j.cell.2015.09.004.

23. Smart, I.H., Dehay, C., Giroud, P., Berland, M., and Kennedy, H. (2002). Unique morphological features of the proliferative zones and postmitotic compartments of the neural epithelium giving rise to striate and extrastriate cortex in the monkey. Cereb Cortex 12, 37–53. 10.1093/cercor/12.1.37.

24. Englund, C., Fink, A., Lau, C., Pham, D., Daza, R.A., Bulfone, A., Kowalczyk, T., and Hevner, R.F. (2005). Pax6, Tbr2, and Tbr1 are expressed sequentially by radial glia, intermediate progenitor cells, and postmitotic neurons in developing neocortex. J Neurosci 25, 247–251. 10.1523/JNEUROSCI.2899-04.2005.

25. Shen, Q., Wang, Y., Dimos, J.T., Fasano, C.A., Phoenix, T.N., Lemischka, I.R., Ivanova, N.B., Stifani, S., Morrisey, E.E., and Temple, S. (2006). The timing of cortical neurogenesis is encoded within lineages of individual progenitor cells. Nat Neurosci 9, 743–751. 10.1038/nn1694.

26. Molyneaux, B.J., Arlotta, P., Menezes, J.R., and Macklis, J.D. (2007). Neuronal subtype specification in the cerebral cortex. Nat Rev Neurosci 8, 427–437. 10.1038/nrn2151.

27. Gaspard, N., Bouschet, T., Hourez, R., Dimidschstein, J., Naeije, G., van den Ameele, J., Espuny-Camacho, I., Herpoel, A., Passante, L., Schiffmann, S.N., et al. (2008). An intrinsic mechanism of corticogenesis from embryonic stem cells. Nature 455, 351–357. 10.1038/nature07287.

28. Okano, H., and Temple, S. (2009). Cell types to order: temporal specification of CNS stem cells. Curr Opin Neurobiol 19, 112–119. 10.1016/j.conb.2009.04.003.

29. Agirman, G., Broix, L., and Nguyen, L. (2017). Cerebral cortex development: an outside-in perspective. FEBS Lett 591, 3978–3992. 10.1002/1873-3468.12924.

30. Oberst, P., Agirman, G., and Jabaudon, D. (2019). Principles of progenitor temporal patterning in the developing invertebrate and vertebrate nervous system. Curr Opin Neurobiol 56, 185–193. 10.1016/j.conb.2019.03.004.

31. Pipicelli, F., Villalba, A., and Hippenmeyer, S. (2025). How radial glia progenitor lineages generate cell-type diversity in the developing cerebral cortex. Curr Opin Neurobiol 93, 103046. 10.1016/j.conb.2025.103046.

32. Greig, L.C., Woodworth, M.B., Galazo, M.J., Padmanabhan, H., and Macklis, J.D. (2013). Molecular logic of neocortical projection neuron specification, development and diversity. Nat Rev Neurosci 14, 755–769. 10.1038/nrn3586.

33. Telley, L., Agirman, G., Prados, J., Amberg, N., Fievre, S., Oberst, P., Bartolini, G., Vitali, I., Cadilhac, C., Hippenmeyer, S., et al. (2019). Temporal patterning of apical progenitors and their daughter neurons in the developing neocortex. Science 364. 10.1126/science.aav2522.

34. Yang, L., Wang, Z., Gao, Y., Li, Z., Liu, G., Xu, Z., Zhang, Z., You, Y., Yang, Z., and Li, X. (2025). Mouse cortical cellular diversification through lineage progression of radial glia. Genes Dev. 10.1101/gad.352826.125.

35. Kriegstein, A., and Alvarez-Buylla, A. (2009). The glial nature of embryonic and adult neural stem cells. Annu Rev Neurosci 32, 149–184. 10.1146/annurev.neuro.051508.135600.

36. Fuentealba, L.C., Rompani, S.B., Parraguez, J.I., Obernier, K., Romero, R., Cepko, C.L., and Alvarez-Buylla, A. (2015). Embryonic Origin of Postnatal Neural Stem Cells. Cell 161, 1644–1655. 10.1016/j.cell.2015.05.041.

37. Coley-O’Rourke, E.J., Lum, G.R., Pronovost, G.N., Yu, L.W., Ozcan, E., Yu, K.B., McDermott, J., Chakhoyan, A., Goldman, E., Vuong, H.E., et al. (2025). Murine maternal microbiome modifies adverse effects of protein undernutrition on offspring neurobehaviour. Nat Microbiol 10, 1648–1664. 10.1038/s41564-025-02022-7.

38. Serpente, P., Zhang, Y., Islimye, E., Hart-Johnson, S., and Gould, A.P. (2022). Quantification of fetal organ sparing in maternal low-protein dietary models. Wellcome Open Research 6, 218.

39. Barbeito-Andres, J., Castro-Fonseca, E., Qiu, L.R., Bernal, V., Lent, R., Henkelman, M., Lukowiak, K., Gleiser, P.M., Hallgrimsson, B., and Gonzalez, P.N. (2019). Region-specific changes in Mus musculus brain size and cell composition under chronic nutrient restriction. J Exp Biol 222. 10.1242/jeb.204651.

40. Chen, W., Liu, N., Shen, S., Zhu, W., Qiao, J., Chang, S., Dong, J., Bai, M., Ma, L., Wang, S., et al. (2021). Fetal growth restriction impairs hippocampal neurogenesis and cognition via Tet1 in offspring. Cell Rep 37, 109912. 10.1016/j.celrep.2021.109912.

41. Gould, J.M., Smith, P.J., Airey, C.J., Mort, E.J., Airey, L.E., Warricker, F.D.M., Pearson-Farr, J.E., Weston, E.C., Gould, P.J.W., Semmence, O.G., et al. (2018). Mouse maternal protein restriction during preimplantation alone permanently alters brain neuron proportion and adult short-term memory. Proc Natl Acad Sci U S A 115, E7398–E7407. 10.1073/pnas.1721876115.

42. Bennis-Taleb, N., Remacle, C., Hoet, J.J., and Reusens, B. (1999). A low-protein isocaloric diet during gestation affects brain development and alters permanently cerebral cortex blood vessels in rat offspring. J Nutr 129, 1613–1619. 10.1093/jn/129.8.1613.

43. Alamy, M., and Bengelloun, W.A. (2012). Malnutrition and brain development: an analysis of the effects of inadequate diet during different stages of life in rat. Neurosci Biobehav Rev 36, 1463–1480. 10.1016/j.neubiorev.2012.03.009.

44. Marwarha, G., Claycombe-Larson, K., Schommer, J., and Ghribi, O. (2017). Maternal low-protein diet decreases brain-derived neurotrophic factor expression in the brains of the neonatal rat offspring. J Nutr Biochem 45, 54–66. 10.1016/j.jnutbio.2017.03.005.

45. Amarger, V., Lecouillard, A., Ancellet, L., Grit, I., Castellano, B., Hulin, P., and Parnet, P. (2014). Protein content and methyl donors in maternal diet interact to influence the proliferation rate and cell fate of neural stem cells in rat hippocampus. Nutrients 6, 4200–4217. 10.3390/nu6104200.

46. Gressens, P., Muaku, S.M., Besse, L., Nsegbe, E., Gallego, J., Delpech, B., Gaultier, C., Evrard, P., Ketelslegers, J.M., and Maiter, D. (1997). Maternal protein restriction early in rat pregnancy alters brain development in the progeny. Brain Res Dev Brain Res 103, 21–35. 10.1016/s0165-3806(97)00109-0.

47. Higgins, J.S., Vaughan, O.R., Fernandez de Liger, E., Fowden, A.L., and Sferruzzi-Perri, A.N. (2016). Placental phenotype and resource allocation to fetal growth are modified by the timing and degree of hypoxia during mouse pregnancy. J Physiol 594, 1341–1356. 10.1113/JP271057.

48. Siragher, E.J., Higgins, J.S., Vaughan, O.R., Fowden, A.L., and Sferruzzi-Perri, A.N. (2026). Conserved gene expression patterns in the placenta underlie pregnancy complications associated with hypoxia in mice and humans. Cell Mol Life Sci 83. 10.1007/s00018-026-06110-7.

49. Chou, F.S., Chen, C.Y., Lee, A.C., and Wang, P.S. (2022). Impaired Cell Cycle Progression and Self-Renewal of Fetal Neural Stem and Progenitor Cells in a Murine Model of Intrauterine Growth Restriction. Front Cell Dev Biol 10, 821848. 10.3389/fcell.2022.821848.

50. Kim, J., and Guan, K.L. (2019). mTOR as a central hub of nutrient signalling and cell growth. Nat Cell Biol 21, 63–71. 10.1038/s41556-018-0205-1.

51. Laplante, M., and Sabatini, D.M. (2012). mTOR signaling in growth control and disease. Cell 149, 274–293. 10.1016/j.cell.2012.03.017.

52. Liu, G.Y., and Sabatini, D.M. (2020). mTOR at the nexus of nutrition, growth, ageing and disease. Nat Rev Mol Cell Biol 21, 183–203. 10.1038/s41580-019-0199-y.

53. Saxton, R.A., and Sabatini, D.M. (2017). mTOR Signaling in Growth, Metabolism, and Disease. Cell 168, 960–976. 10.1016/j.cell.2017.02.004.

54. Wullschleger, S., Loewith, R., and Hall, M.N. (2006). TOR signaling in growth and metabolism. Cell 124, 471–484. 10.1016/j.cell.2006.01.016.

55. Brugarolas, J., Lei, K., Hurley, R.L., Manning, B.D., Reiling, J.H., Hafen, E., Witters, L.A., Ellisen, L.W., and Kaelin, W.G., Jr. (2004). Regulation of mTOR function in response to hypoxia by REDD1 and the TSC1/TSC2 tumor suppressor complex. Genes Dev 18, 2893–2904. 10.1101/gad.1256804.

56. Hartman, N.W., Lin, T.V., Zhang, L., Paquelet, G.E., Feliciano, D.M., and Bordey, A. (2013). mTORC1 targets the translational repressor 4E-BP2, but not S6 kinase 1/2, to regulate neural stem cell self-renewal in vivo. Cell Rep 5, 433–444. 10.1016/j.celrep.2013.09.017.

57. Ka, M., Condorelli, G., Woodgett, J.R., and Kim, W.-Y. (2014). mTOR regulates brain morphogenesis by mediating GSK3 signaling. Development 141, 4076–4086. 10.1242/dev.108282.

58. Cloetta, D., Thomanetz, V., Baranek, C., Lustenberger, R.M., Lin, S., Oliveri, F., Atanasoski, S., and Ruegg, M.A. (2013). Inactivation of mTORC1 in the developing brain causes microcephaly and affects gliogenesis. J Neurosci 33, 7799–7810. 10.1523/JNEUROSCI.3294-12.2013.

59. Geben, L.C., Brockman, A.A., Chalkley, M.B.L., Sweet, S.R., Gallagher, J.E., Scheuing, A.L., Simerly, R.B., Ess, K.C., Irish, J.M., and Ihrie, R.A. (2023). Dephosphorylation of 4EBP1/2 Induces Prenatal Neural Stem Cell Quiescence. bioRxiv. 10.1101/2023.02.14.528513.

60. Way, S.W., McKenna, J., 3rd, Mietzsch, U., Reith, R.M., Wu, H.C., and Gambello, M.J. (2009). Loss of Tsc2 in radial glia models the brain pathology of tuberous sclerosis complex in the mouse. Hum Mol Genet 18, 1252–1265. 10.1093/hmg/ddp025.

61. Magri, L., Cambiaghi, M., Cominelli, M., Alfaro-Cervello, C., Cursi, M., Pala, M., Bulfone, A., Garcia-Verdugo, J.M., Leocani, L., Minicucci, F., et al. (2011). Sustained activation of mTOR pathway in embryonic neural stem cells leads to development of tuberous sclerosis complex-associated lesions. Cell Stem Cell 9, 447–462. 10.1016/j.stem.2011.09.008.

62. Kassai, H., Sugaya, Y., Noda, S., Nakao, K., Maeda, T., Kano, M., and Aiba, A. (2014). Selective activation of mTORC1 signaling recapitulates microcephaly, tuberous sclerosis, and neurodegenerative diseases. Cell Rep 7, 1626–1639. 10.1016/j.celrep.2014.04.048.

63. Andrews, M.G., Subramanian, L., and Kriegstein, A.R. (2020). mTOR signaling regulates the morphology and migration of outer radial glia in developing human cortex. Elife 9. 10.7554/eLife.58737.

64. Zhang, C., Liang, D., Ercan-Sencicek, A.G., Bulut, A.S., Cortes, J., Cheng, I.Q., Henegariu, O., Nishimura, S., Wang, X., Peksen, A.B., et al. (2025). Dysregulation of mTOR signalling is a converging mechanism in lissencephaly. Nature 638, 172–181. 10.1038/s41586-024-08341-9.

65. Pollen, A.A., Bhaduri, A., Andrews, M.G., Nowakowski, T.J., Meyerson, O.S., Mostajo-Radji, M.A., Di Lullo, E., Alvarado, B., Bedolli, M., Dougherty, M.L., et al. (2019). Establishing Cerebral Organoids as Models of Human-Specific Brain Evolution. Cell 176, 743–756 e717. 10.1016/j.cell.2019.01.017.

66. Van Heurck, R., Bonnefont, J., Wojno, M., Suzuki, I.K., Velez-Bravo, F.D., Erkol, E., Nguyen, D.T., Herpoel, A., Bilheu, A., Beckers, S., et al. (2023). CROCCP2 acts as a human-specific modifier of cilia dynamics and mTOR signaling to promote expansion of cortical progenitors. Neuron 111, 65–80 e66. 10.1016/j.neuron.2022.10.018.

67. Liu, J.P., Baker, J., Perkins, A.S., Robertson, E.J., and Efstratiadis, A. (1993). Mice carrying null mutations of the genes encoding insulin-like growth factor I (Igf-1) and type 1 IGF receptor (Igf1r). Cell 75, 59–72.

68. Ye, P., Li, L., Richards, R.G., DiAugustine, R.P., and D’Ercole, A.J. (2002). Myelination is altered in insulin-like growth factor-I null mutant mice. J Neurosci 22, 6041–6051. 10.1523/JNEUROSCI.22-14-06041.2002.

69. Joseph D’Ercole, A., and Ye, P. (2008). Expanding the mind: insulin-like growth factor I and brain development. Endocrinology 149, 5958–5962. 10.1210/en.2008-0920.

70. Davenport, M.L., D’Ercole, A.J., and Underwood, L.E. (1990). Effect of maternal fasting on fetal growth, serum insulin-like growth factors (IGFs), and tissue IGF messenger ribonucleic acids. Endocrinology 126, 2062–2067. 10.1210/endo-126-4-2062.

71. Martin-Estal, I., de la Garza, R.G., and Castilla-Cortazar, I. (2016). Intrauterine Growth Retardation (IUGR) as a Novel Condition of Insulin-Like Growth Factor-1 (IGF-1) Deficiency. Rev Physiol Biochem Pharmacol 170, 1–35. 10.1007/112_2015_5001.

72. Lee, K.H., Calikoglu, A.S., Ye, P., and D’Ercole, A.J. (1999). Insulin-like growth factor-I (IGF-I) ameliorates and IGF binding protein-1 (IGFBP-1) exacerbates the effects of undernutrition on brain growth during early postnatal life: studies in IGF-I and IGFBP-1 transgenic mice. Pediatr Res 45, 331–336. 10.1203/00006450-199903000-00007.

73. Calikoglu, A., Karayal, A., and D’Ercole, A. (2001). Nutritional regulation of IGF-I expression during brain development in mice. Pediatr Res 49, 197–202. 10.1203/00006450-200102000-00011.

74. Setia, S., Sridhar, M.G., Bhat, V., Chaturvedula, L., Vinayagamoorti, R., and John, M. (2006). Insulin sensitivity and insulin secretion at birth in intrauterine growth retarded infants. Pathology 38, 236–238. 10.1080/00313020600696256.

75. Hevner, R.F., Shi, L., Justice, N., Hsueh, Y., Sheng, M., Smiga, S., Bulfone, A., Goffinet, A.M., Campagnoni, A.T., and Rubenstein, J.L. (2001). Tbr1 regulates differentiation of the preplate and layer 6. Neuron 29, 353–366. 10.1016/s0896-6273(01)00211-2.

76. Arlotta, P., Molyneaux, B.J., Chen, J., Inoue, J., Kominami, R., and Macklis, J.D. (2005). Neuronal subtype-specific genes that control corticospinal motor neuron development in vivo. Neuron 45, 207–221. 10.1016/j.neuron.2004.12.036.

77. Britanova, O., Akopov, S., Lukyanov, S., Gruss, P., and Tarabykin, V. (2005). Novel transcription factor Satb2 interacts with matrix attachment region DNA elements in a tissue-specific manner and demonstrates cell-type-dependent expression in the developing mouse CNS. Eur J Neurosci 21, 658–668. 10.1111/j.1460-9568.2005.03897.x.

78. Huang, W., Bhaduri, A., Velmeshev, D., Wang, S., Wang, L., Rottkamp, C.A., Alvarez-Buylla, A., Rowitch, D.H., and Kriegstein, A.R. (2020). Origins and Proliferative States of Human Oligodendrocyte Precursor Cells. Cell 182, 594–608 e511. 10.1016/j.cell.2020.06.027.

79. Ducker, G.S., and Rabinowitz, J.D. (2017). One-Carbon Metabolism in Health and Disease. Cell Metab 25, 27–42. 10.1016/j.cmet.2016.08.009.

80. Lin, K.L., Chou, C.H., Hsieh, S.C., Hwa, S.Y., Lee, M.T., and Wang, F.F. (2010). Transcriptional upregulation of DDR2 by ATF4 facilitates osteoblastic differentiation through p38 MAPK-mediated Runx2 activation. J Bone Miner Res 25, 2489–2503. 10.1002/jbmr.159.

81. Adams, C.M. (2007). Role of the transcription factor ATF4 in the anabolic actions of insulin and the anti-anabolic actions of glucocorticoids. J Biol Chem 282, 16744–16753. 10.1074/jbc.M610510200.

82. Fingar, D.C., Richardson, C.J., Tee, A.R., Cheatham, L., Tsou, C., and Blenis, J. (2004). mTOR controls cell cycle progression through its cell growth effectors S6K1 and 4E-BP1/eukaryotic translation initiation factor 4E. Mol Cell Biol 24, 200–216. 10.1128/MCB.24.1.200-216.2004.

83. Harding, H.P., Zhang, Y., Zeng, H., Novoa, I., Lu, P.D., Calfon, M., Sadri, N., Yun, C., Popko, B., Paules, R., et al. (2003). An integrated stress response regulates amino acid metabolism and resistance to oxidative stress. Mol Cell 11, 619–633. 10.1016/s1097-2765(03)00105-9.

84. Ben-Sahra, I., Hoxhaj, G., Ricoult, S.J.H., Asara, J.M., and Manning, B.D. (2016). mTORC1 induces purine synthesis through control of the mitochondrial tetrahydrofolate cycle. Science 351, 728–733. 10.1126/science.aad0489.

85. Torrence, M.E., MacArthur, M.R., Hosios, A.M., Valvezan, A.J., Asara, J.M., Mitchell, J.R., and Manning, B.D. (2021). The mTORC1-mediated activation of ATF4 promotes protein and glutathione synthesis downstream of growth signals. Elife 10. 10.7554/eLife.63326.

86. Labbe, K., LeBon, L., King, B., Vu, N., Stoops, E.H., Ly, N., Lefebvre, A., Seitzer, P., Krishnan, S., Heo, J.M., et al. (2024). Specific activation of the integrated stress response uncovers regulation of central carbon metabolism and lipid droplet biogenesis. Nat Commun 15, 8301. 10.1038/s41467-024-52538-5.

87. Walter, P., and Ron, D. (2011). The unfolded protein response: from stress pathway to homeostatic regulation. Science 334, 1081–1086. 10.1126/science.1209038.

88. Ryoo, H.D. (2024). The integrated stress response in metabolic adaptation. J Biol Chem 300, 107151. 10.1016/j.jbc.2024.107151.

89. Harding, H.P., Novoa, I., Zhang, Y., Zeng, H., Wek, R., Schapira, M., and Ron, D. (2000). Regulated translation initiation controls stress-induced gene expression in mammalian cells. Mol Cell 6, 1099–1108. 10.1016/s1097-2765(00)00108-8.

90. Frank, C.L., Ge, X., Xie, Z., Zhou, Y., and Tsai, L.H. (2010). Control of activating transcription factor 4 (ATF4) persistence by multisite phosphorylation impacts cell cycle progression and neurogenesis. J Biol Chem 285, 33324–33337. 10.1074/jbc.M110.140699.

91. Laguesse, S., Creppe, C., Nedialkova, D.D., Prevot, P.P., Borgs, L., Huysseune, S., Franco, B., Duysens, G., Krusy, N., Lee, G., et al. (2015). A Dynamic Unfolded Protein Response Contributes to the Control of Cortical Neurogenesis. Dev Cell 35, 553–567. 10.1016/j.devcel.2015.11.005.

92. Selvarajah, B., Azuelos, I., Platé, M., Guillotin, D., Forty, E.J., Contento, G., Woodcock, H.V., Redding, M., Taylor, A., Brunori, G., et al. (2019). mTORC1 amplifies the ATF4-dependent de novo serine-glycine pathway to supply glycine during TGF-β1–induced collagen biosynthesis. Science Signaling 12, eaav3048. 10.1126/scisignal.aav3048.

93. Park, Y., Reyna-Neyra, A., Philippe, L., and Thoreen, C.C. (2017). mTORC1 Balances Cellular Amino Acid Supply with Demand for Protein Synthesis through Post-transcriptional Control of ATF4. Cell Rep 19, 1083–1090. 10.1016/j.celrep.2017.04.042.

94. Doolittle, W.K.L., Park, S., Lee, S.G., Jeong, S., Lee, G., Ryu, D., Schoonjans, K., Auwerx, J., Lee, J., and Jo, Y.S. (2022). Non-genomic activation of the AKT-mTOR pathway by the mitochondrial stress response in thyroid cancer. Oncogene 41, 4893–4904. 10.1038/s41388-022-02484-7.

95. Li, T.Y., Wang, Q., Gao, A.W., Li, X., Sun, Y., Mottis, A., Shong, M., and Auwerx, J. (2023). Lysosomes mediate the mitochondrial UPR via mTORC1-dependent ATF4 phosphorylation. Cell Discovery 9, 92. 10.1038/s41421-023-00589-1.

96. Li, J., Kim, S.G., and Blenis, J. (2014). Rapamycin: one drug, many effects. Cell Metab 19, 373–379. 10.1016/j.cmet.2014.01.001.

97. Yamaguchi, S., Ishihara, H., Yamada, T., Tamura, A., Usui, M., Tominaga, R., Munakata, Y., Satake, C., Katagiri, H., Tashiro, F., et al. (2008). ATF4-mediated induction of 4E-BP1 contributes to pancreatic beta cell survival under endoplasmic reticulum stress. Cell Metab 7, 269–276. 10.1016/j.cmet.2008.01.008.

98. Gorski, J.A., Talley, T., Qiu, M., Puelles, L., Rubenstein, J.L., and Jones, K.R. (2002). Cortical excitatory neurons and glia, but not GABAergic neurons, are produced in the Emx1-expressing lineage. J Neurosci 22, 6309–6314. 10.1523/JNEUROSCI.22-15-06309.2002.

99. Ebert, S.M., Dyle, M.C., Kunkel, S.D., Bullard, S.A., Bongers, K.S., Fox, D.K., Dierdorff, J.M., Foster, E.D., and Adams, C.M. (2012). Stress-induced skeletal muscle Gadd45a expression reprograms myonuclei and causes muscle atrophy. J Biol Chem 287, 27290–27301. 10.1074/jbc.M112.374777.

100. Labrador, J.P., Azcoitia, V., Tuckermann, J., Lin, C., Olaso, E., Manes, S., Bruckner, K., Goergen, J.L., Lemke, G., Yancopoulos, G., et al. (2001). The collagen receptor DDR2 regulates proliferation and its elimination leads to dwarfism. EMBO Rep 2, 446–452. 10.1093/embo-reports/kve094.

101. Trono, P., Masi, I., Ottavi, F., and Rosano, L. (2026). Decoding collagen cues: the interplay of integrins and discoidin domain receptors in health and disease. J Biomed Sci 33, 8. 10.1186/s12929-025-01211-0.

102. Corsa, C.A., Brenot, A., Grither, W.R., Van Hove, S., Loza, A.J., Zhang, K., Ponik, S.M., Liu, Y., DeNardo, D.G., Eliceiri, K.W., et al. (2016). The Action of Discoidin Domain Receptor 2 in Basal Tumor Cells and Stromal Cancer-Associated Fibroblasts Is Critical for Breast Cancer Metastasis. Cell Rep 15, 2510–2523. 10.1016/j.celrep.2016.05.033.

103. Sharma, D., Shastri, S., and Sharma, P. (2016). Intrauterine Growth Restriction: Antenatal and Postnatal Aspects. Clin Med Insights Pediatr 10, 67–83. 10.4137/CMPed.S40070.

104. Rayon, T., Stamataki, D., Perez-Carrasco, R., Garcia-Perez, L., Barrington, C., Melchionda, M., Exelby, K., Lazaro, J., Tybulewicz, V.L.J., Fisher, E.M.C., and Briscoe, J. (2020). Species-specific pace of development is associated with differences in protein stability. Science 369. 10.1126/science.aba7667.

105. Iwata, R., Casimir, P., Erkol, E., Boubakar, L., Planque, M., Gallego Lopez, I.M., Ditkowska, M., Gaspariunaite, V., Beckers, S., Remans, D., et al. (2023). Mitochondria metabolism sets the species-specific tempo of neuronal development. Science 379, eabn4705. 10.1126/science.abn4705.

106. Tameire, F., Verginadis, II, Leli, N.M., Polte, C., Conn, C.S., Ojha, R., Salas Salinas, C., Chinga, F., Monroy, A.M., Fu, W., et al. (2019). ATF4 couples MYC-dependent translational activity to bioenergetic demands during tumour progression. Nat Cell Biol 21, 889–899. 10.1038/s41556-019-0347-9.

107. Chen, C.W., Papadopoli, D., Szkop, K.J., Guan, B.J., Alzahrani, M., Wu, J., Jobava, R., Asraf, M.M., Krokowski, D., Vourekas, A., et al. (2025). Plasticity of the mammalian integrated stress response. Nature 641, 1319–1328. 10.1038/s41586-025-08794-6.

108. Bernard, C. (1865). Introduction à l’étude de là médecine expérimentale. LIBRAIRES DE L’ACADÉMIE IMPÉRIALE DE MEDECINE.

109. Cannon, W.B. (1929). Orgnization for Physiological Homeostasis. Physiological Reviews 9. 10.1152/physrev.1929.9.3.399.

110. Sterling, P., and Eyer, J. (1988). Allostasis: A new paradigm to explain arousal pathology. In Handbook of life stress, cognition and health., (John Wiley & Sons), pp. 629–649.

111. Chen, C., Zhang, Z., Liu, C., Wang, B., Liu, P., Fang, S., Yang, F., You, Y., and Li, X. (2022). ATF4-dependent fructolysis fuels growth of glioblastoma multiforme. Nat Commun 13, 6108. 10.1038/s41467-022-33859-9.

112. Wu, D., and Liang, J. (2024). Activating transcription factor 4: a regulator of stress response in human cancers. Front Cell Dev Biol 12, 1370012. 10.3389/fcell.2024.1370012.

113. Stein, J.L., Medland, S.E., Vasquez, A.A., Hibar, D.P., Senstad, R.E., Winkler, A.M., Toro, R., Appel, K., Bartecek, R., Bergmann, O., et al. (2012). Identification of common variants associated with human hippocampal and intracranial volumes. Nat Genet 44, 552–561. 10.1038/ng.2250.

114. Hebron, M., Peyton, M., Liu, X., Gao, X., Wang, R., Lonskaya, I., and Moussa, C.E. (2017). Discoidin domain receptor inhibition reduces neuropathology and attenuates inflammation in neurodegeneration models. J Neuroimmunol 311, 1–9. 10.1016/j.jneuroim.2017.07.009.

115. Min, Y., Wang, X., Is, O., Patel, T.A., Gao, J., Reddy, J.S., Quicksall, Z.S., Nguyen, T., Lin, S., Tutor-New, F.Q., et al. (2023). Cross species systems biology discovers glial DDR2, STOM, and KANK2 as therapeutic targets in progressive supranuclear palsy. Nat Commun 14, 6801. 10.1038/s41467-023-42626-3.

116. Wang, P., Lin, M., Pedrosa, E., Hrabovsky, A., Zhang, Z., Guo, W., Lachman, H.M., and Zheng, D. (2015). CRISPR/Cas9-mediated heterozygous knockout of the autism gene CHD8 and characterization of its transcriptional networks in neurodevelopment. Mol Autism 6, 55. 10.1186/s13229-015-0048-6.

117. Trono, P., Ottavi, F., and Rosano, L. (2024). Novel insights into the role of Discoidin domain receptor 2 (DDR2) in cancer progression: a new avenue of therapeutic intervention. Matrix Biol 125, 31–39. 10.1016/j.matbio.2023.12.003.

118. Gonzalez, M.E., Martin, E.E., Anwar, T., Arellano-Garcia, C., Medhora, N., Lama, A., Chen, Y.C., Tanager, K.S., Yoon, E., Kidwell, K.M., et al. (2017). Mesenchymal Stem Cell-Induced DDR2 Mediates Stromal-Breast Cancer Interactions and Metastasis Growth. Cell Rep 18, 1215–1228. 10.1016/j.celrep.2016.12.079.

119. Xie, B., Lin, W., Ye, J., Wang, X., Zhang, B., Xiong, S., Li, H., and Tan, G. (2015). DDR2 facilitates hepatocellular carcinoma invasion and metastasis via activating ERK signaling and stabilizing SNAIL1. J Exp Clin Cancer Res 34, 101. 10.1186/s13046-015-0218-6.

120. Iwai, L.K., Payne, L.S., Luczynski, M.T., Chang, F., Xu, H., Clinton, R.W., Paul, A., Esposito, E.A., Gridley, S., Leitinger, B., et al. (2013). Phosphoproteomics of collagen receptor networks reveals SHP-2 phosphorylation downstream of wild-type DDR2 and its lung cancer mutants. Biochem J 454, 501–513. 10.1042/BJ20121750.

121. Xu, X., Duan, X., Wang, S., Zhang, Y., Gao, Y., Xu, X., Yeerkenbieke, G., Zhou, J., and Li, J. (2023). Special issue “The advance of solid tumor research in China“: Discoidin domain receptor 2 promotes colorectal cancer metastasis by regulating epithelial mesenchymal transition via activating AKT signaling. Int J Cancer 152, 51–65. 10.1002/ijc.34227.

122. Leitinger, B., and Kwan, A.P.L. (2006). The discoidin domain receptor DDR2 is a receptor for type X collagen. Matrix Biology 25, 355–364. 10.1016/j.matbio.2006.05.006.

123. Shrivastava, A., Radziejewski, C., Campbell, E., Kovac, L., McGlynn, M., Ryan, T.E., Davis, S., Goldfarb, M.P., Glass, D.J., Lemke, G., and Yancopoulos, G.D. (1997). An orphan receptor tyrosine kinase family whose members serve as nonintegrin collagen receptors. Mol Cell 1, 25–34. 10.1016/s1097-2765(00)80004-0.

124. Vogel, W., Gish, G.D., Alves, F., and Pawson, T. (1997). The discoidin domain receptor tyrosine kinases are activated by collagen. Mol Cell 1, 13–23. 10.1016/s1097-2765(00)80003-9.

125. Konitsiotis, A.D., Raynal, N., Bihan, D., Hohenester, E., Farndale, R.W., and Leitinger, B. (2008). Characterization of high affinity binding motifs for the discoidin domain receptor DDR2 in collagen. J Biol Chem 283, 6861–6868. 10.1074/jbc.M709290200.

126. D’Arcy, B.R., Lennox, A.L., Manso Musso, C., Bracher, A., Escobar-Tomlienovich, C., Perez-Sanchez, S., and Silver, D.L. (2023). Non-muscle myosins control radial glial basal endfeet to mediate interneuron organization. PLoS Biol 21, e3001926. 10.1371/journal.pbio.3001926.

127. Percie du Sert, N., Hurst, V., Ahluwalia, A., Alam, S., Avey, M.T., Baker, M., Browne, W.J., Clark, A., Cuthill, I.C., Dirnagl, U., et al. (2020). The ARRIVE guidelines 2.0: Updated guidelines for reporting animal research. PLoS Biol 18, e3000410. 10.1371/journal.pbio.3000410.

128. Arnold, K., Sarkar, A., Yram, M.A., Polo, J.M., Bronson, R., Sengupta, S., Seandel, M., Geijsen, N., and Hochedlinger, K. (2011). Sox2(+) adult stem and progenitor cells are important for tissue regeneration and survival of mice. Cell Stem Cell 9, 317–329. 10.1016/j.stem.2011.09.001.

129. Srinivas, S., Watanabe, T., Lin, C.S., William, C.M., Tanabe, Y., Jessell, T.M., and Costantini, F. (2001). Cre reporter strains produced by targeted insertion of EYFP and ECFP into the ROSA26 locus. BMC Dev Biol 1, 4. 10.1186/1471-213x-1-4.

130. McCarty, R., and Lee, J.H. (1996). Maternal influences on adult blood pressure of SHRs: a single pup cross-fostering study. Physiol Behav 59, 71–75. 10.1016/0031-9384(95)02034-9.

131. Hardman, M.J., Sisi, P., Banbury, D.N., and Byrne, C. (1998). Patterned acquisition of skin barrier function during development. Development 125, 1541–1552. 10.1242/dev.125.8.1541.

132. McCarthy, R., Martin-Fairey, C., Sojka, D.K., Herzog, E.D., Jungheim, E.S., Stout, M.J., Fay, J.C., Mahendroo, M., Reese, J., Herington, J.L., et al. (2018). Mouse models of preterm birth: suggested assessment and reporting guidelines. Biol Reprod 99, 922–937. 10.1093/biolre/ioy109.

133. McLeod, M.J. (1980). Differential staining of cartilage and bone in whole mouse fetuses by alcian blue and alizarin red S. Teratology 22, 299–301. 10.1002/tera.1420220306.

134. Rigueur, D., and Lyons, K.M. (2014). Whole-mount skeletal staining. Methods Mol Biol 1130, 113–121. 10.1007/978-1-62703-989-5_9.

135. Matsuda, T., and Cepko, C.L. (2004). Electroporation and RNA interference in the rodent retina in vivo and in vitro. Proc Natl Acad Sci U S A 101, 16–22. 10.1073/pnas.2235688100.

136. Schmidt, U., Weigert, M., Broaddus, C., and Myers, G. (2018). Cell Detection with Star-Convex Polygons. held in Cham, 2018//. A.F. Frangi, J.A. Schnabel, C. Davatzikos, C. Alberola-López, and G. Fichtinger, eds. (Springer International Publishing), pp. 265–273.

137. Livak, K.J., and Schmittgen, T.D. (2001). Analysis of relative gene expression data using real-time quantitative PCR and the 2(-Delta Delta C(T)) Method. Methods 25, 402–408. 10.1006/meth.2001.1262.

138. Li, B., and Dewey, C.N. (2011). RSEM: accurate transcript quantification from RNA-Seq data with or without a reference genome. BMC Bioinformatics 12, 323. 10.1186/1471-2105-12-323.

139. Dobin, A., Davis, C.A., Schlesinger, F., Drenkow, J., Zaleski, C., Jha, S., Batut, P., Chaisson, M., and Gingeras, T.R. (2013). STAR: ultrafast universal RNA-seq aligner. Bioinformatics 29, 15–21. 10.1093/bioinformatics/bts635.

140. Love, M.I., Huber, W., and Anders, S. (2014). Moderated estimation of fold change and dispersion for RNA-seq data with DESeq2. Genome Biol 15, 550. 10.1186/s13059-014-0550-8.

141. Huang, D.W., Sherman, B.T., Tan, Q., Collins, J.R., Alvord, W.G., Roayaei, J., Stephens, R., Baseler, M.W., Lane, H.C., and Lempicki, R.A. (2007). The DAVID Gene Functional Classification Tool: a novel biological module-centric algorithm to functionally analyze large gene lists. Genome Biol 8, R183. 10.1186/gb-2007-8-9-r183.

142. Subramanian, A., Tamayo, P., Mootha, V.K., Mukherjee, S., Ebert, B.L., Gillette, M.A., Paulovich, A., Pomeroy, S.L., Golub, T.R., Lander, E.S., and Mesirov, J.P. (2005). Gene set enrichment analysis: a knowledge-based approach for interpreting genome-wide expression profiles. Proc Natl Acad Sci U S A 102, 15545–15550. 10.1073/pnas.0506580102.

143. Barrett, T., Wilhite, S.E., Ledoux, P., Evangelista, C., Kim, I.F., Tomashevsky, M., Marshall, K.A., Phillippy, K.H., Sherman, P.M., Holko, M., et al. (2013). NCBI GEO: archive for functional genomics data sets--update. Nucleic Acids Res 41, D991–995. 10.1093/nar/gks1193.

144. Edgar, R., Domrachev, M., and Lash, A.E. (2002). Gene Expression Omnibus: NCBI gene expression and hybridization array data repository. Nucleic Acids Res 30, 207–210. 10.1093/nar/30.1.207.

145. Rosianu, F., Mihaylov, S.R., Eder, N., Martiniuc, A., Claxton, S., Flynn, H.R., Jalal, S., Domart, M.C., Collinson, L., Skehel, M., et al. (2023). Loss of NDR1/2 kinases impairs endomembrane trafficking and autophagy leading to neurodegeneration. Life Sci Alliance 6. 10.26508/lsa.202201712.

146. Jiang, X., Bomgarden, R., Brown, J., Drew, D.L., Robitaille, A.M., Viner, R., and Huhmer, A.R. (2017). Sensitive and Accurate Quantitation of Phosphopeptides Using TMT Isobaric Labeling Technique. J Proteome Res 16, 4244–4252. 10.1021/acs.jproteome.7b00610.

147. Cox, J., and Mann, M. (2008). MaxQuant enables high peptide identification rates, individualized p.p.b.-range mass accuracies and proteome-wide protein quantification. Nat Biotechnol 26, 1367–1372. 10.1038/nbt.1511.

148. Tyanova, S., Temu, T., and Cox, J. (2016). The MaxQuant computational platform for mass spectrometry-based shotgun proteomics. Nat Protoc 11, 2301–2319. 10.1038/nprot.2016.136.

149. Perez-Riverol, Y., Bandla, C., Kundu, D.J., Kamatchinathan, S., Bai, J., Hewapathirana, S., John, N.S., Prakash, A., Walzer, M., Wang, S., and Vizcaino, J.A. (2025). The PRIDE database at 20 years: 2025 update. Nucleic Acids Res 53, D543–D553. 10.1093/nar/gkae1011.

150. Kreuzaler, P., Inglese, P., Ghanate, A., Gjelaj, E., Wu, V., Panina, Y., Mendez-Lucas, A., MacLachlan, C., Patani, N., Hubert, C.B., et al. (2023). Vitamin B(5) supports MYC oncogenic metabolism and tumor progression in breast cancer. Nat Metab 5, 1870–1886. 10.1038/s42255-023-00915-7.

151. MacRae, J.I., Dixon, M.W., Dearnley, M.K., Chua, H.H., Chambers, J.M., Kenny, S., Bottova, I., Tilley, L., and McConville, M.J. (2013). Mitochondrial metabolism of sexual and asexual blood stages of the malaria parasite Plasmodium falciparum. BMC Biol 11, 67. 10.1186/1741-7007-11-67.

152. Yurekten, O., Payne, T., Tejera, N., Amaladoss, F.X., Martin, C., Williams, M., and O’Donovan, C. (2024). MetaboLights: open data repository for metabolomics. Nucleic Acids Res 52, D640–D646. 10.1093/nar/gkad1045.

