## Supplemental Figures for "Temporal adaptations of neural stem cells drive brain sparing during fetal growth restriction"

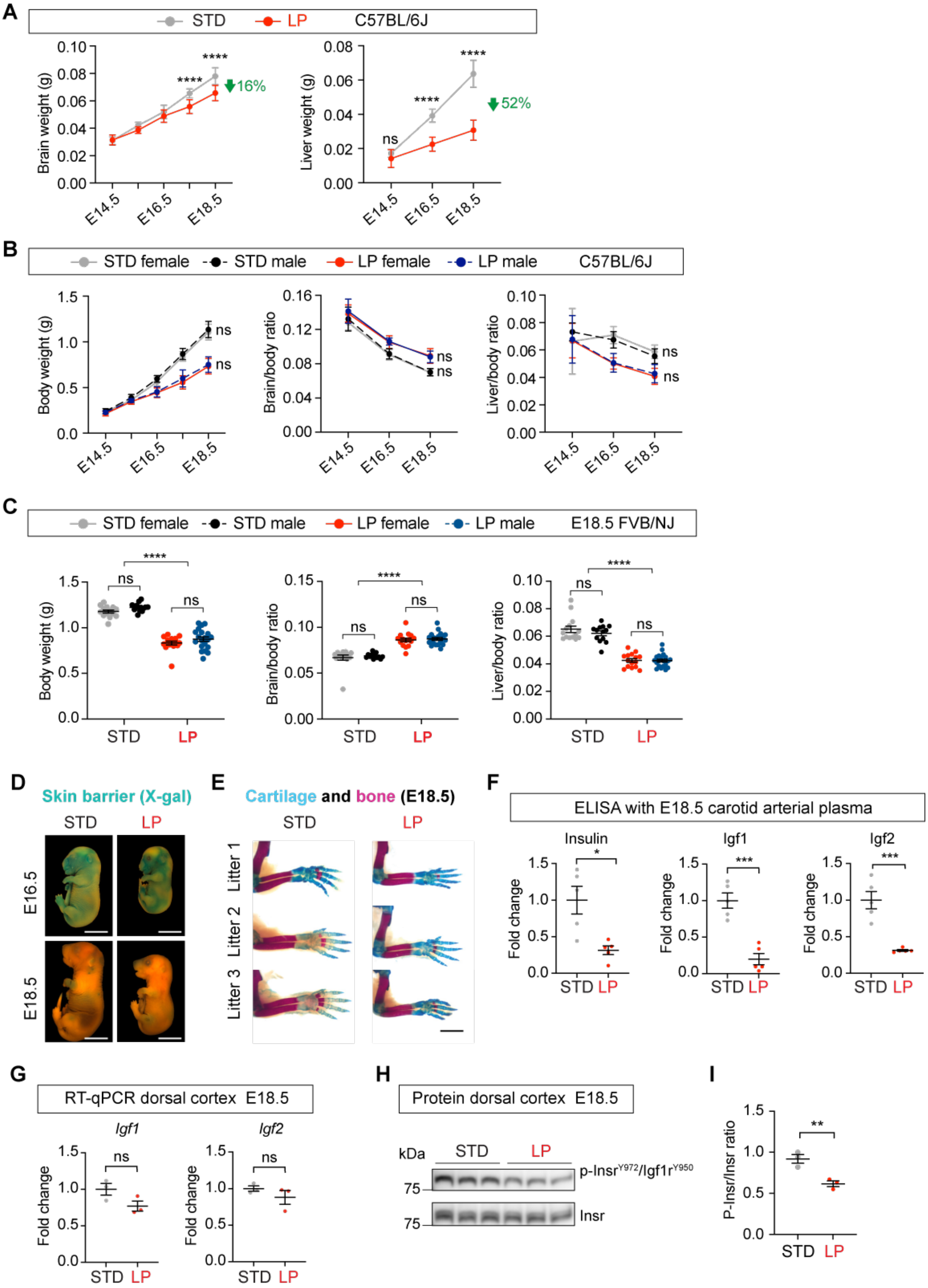

A
STD
LP
C57BL/6J
Brain weight (g)
0.10
0.08
0.06
0.04
0.02
0.00
****
****
16%
E14.5
E16.5
E18.5
Liver weight (g)
0.08
0.06
0.04
0.02
0.00
ns
****
****
52%
E14.5
E16.5
E18.5
B
STD female
STD male
LP female
LP male
C57BL/6J
Body weight (g)
1.5
1.0
0.5
0.0
ns
ns
E14.5
E16.5
E18.5
Brain/body ratio
0.16
0.12
0.08
0.04
0.00
ns
ns
E14.5
E16.5
E18.5
Liver/body ratio
0.10
0.08
0.06
0.04
0.02
0.00
ns
ns
E14.5
E16.5
E18.5
C
STD female
STD male
LP female
LP male
E18.5 FVB/NJ
Body weight (g)
1.5
1.0
0.5
0.0
****
ns
ns
STD
LP
Brain/body ratio
0.15
0.10
0.05
0.00
****
ns
ns
STD
LP
Liver/body ratio
0.10
0.08
0.06
0.04
0.02
0.00
****
ns
ns
STD
LP
D
Skin barrier (X-gal)
STD
LP
E16.5
E18.5
E
Cartilage and bone (E18.5)
STD
LP
Litter 1
Litter 2
Litter 3
F
ELISA with E18.5 carotid arterial plasma
Insulin
Fold change
1.5
1.0
0.5
0.0
*
STD
LP
Igf1
Fold change
1.5
1.0
0.5
0.0
***
STD
LP
Igf2
Fold change
1.5
1.0
0.5
0.0
***
STD
LP
G
RT-qPCR dorsal cortex E18.5
*Igf1*
Fold change
1.5
1.0
0.5
0.0
ns
STD
LP
*Igf2*
Fold change
1.5
1.0
0.5
0.0
ns
STD
LP
H
Protein dorsal cortex E18.5
kDa
STD
LP
75
p-Insr$^{Y972}$/Igf1r$^{Y950}$
75
Insr
I
P-Insr/Insr ratio
1.5
1.0
0.5
0.0
**
STD
LP

**Figure S1. LP brain sparing applies across sex and genetic background with little/no global developmental delay, Related to Figure 1.**

(A) Time course of STD and LP brain and liver weights from E14.5 to E18.5 in the C57BL/6J background. All measurements and numbers of embryos and dams are given in **Table S1**.

(B) Time course of male and female STD and LP brain weights, brain-to-body and liver-to-body ratios from E14.5 to E18.5 in the C57BL/6J background.

(C) E18.5 brain weights, brain-to-body and liver-to-body ratios from STD and LP fetuses in the FVB/J genetic background. All measurements and numbers of embryos and dams are given in **Table S2**.

(D) Skin barrier formation, marked by decreased X-gal staining, in STD and LP embryos at E16.5 and E18.5 (n= 3 animals from 3 dams per group). Scale bar, 0.5 cm.

(E) Forelimb cartilage (Alcian blue staining) and bone (Alizarin red staining) of STD and LP embryos at E18.5 (n = 6 animals from 3 dams per group). Scale bar, 1 mm.

(F) Insulin, Igf1 and Igf2 levels in carotid arterial plasma from STD or LP fetuses at E18.5 (n = 5 animals from 5 dams per group).

(G) *Igf1* and *Igf2* mRNA expression, measured by RT-qPCR, in extracts of dorsal cortices from E18.5 STD or LP embryos (n = 3 animals from 3 dams per group).

(H and I) Phospho-Insr$^{Y972}$/phospho-Igfr$^{Y950}$ and total Igf1r expression in dorsal cortical extracts from E18.5 STD or LP embryos, analyzed by western blot and quantified using normalization to total Insr (n = 3 animals from 3 dams per group).

Data are presented as mean ± SD for (A) – (C) and mean ± SEM for (F), (G) and (I). For (A) – (C), $p$ values were calculated using a linear mixed-effects model (see Methods). For (F), (G) and (I), $p$ values were calculated using unpaired two-tailed Student’s $t$ test. *$p < 0.05$; **$p < 0.01$; ***$p < 0.001$; ****$p < 0.0001$; ns, not significant.

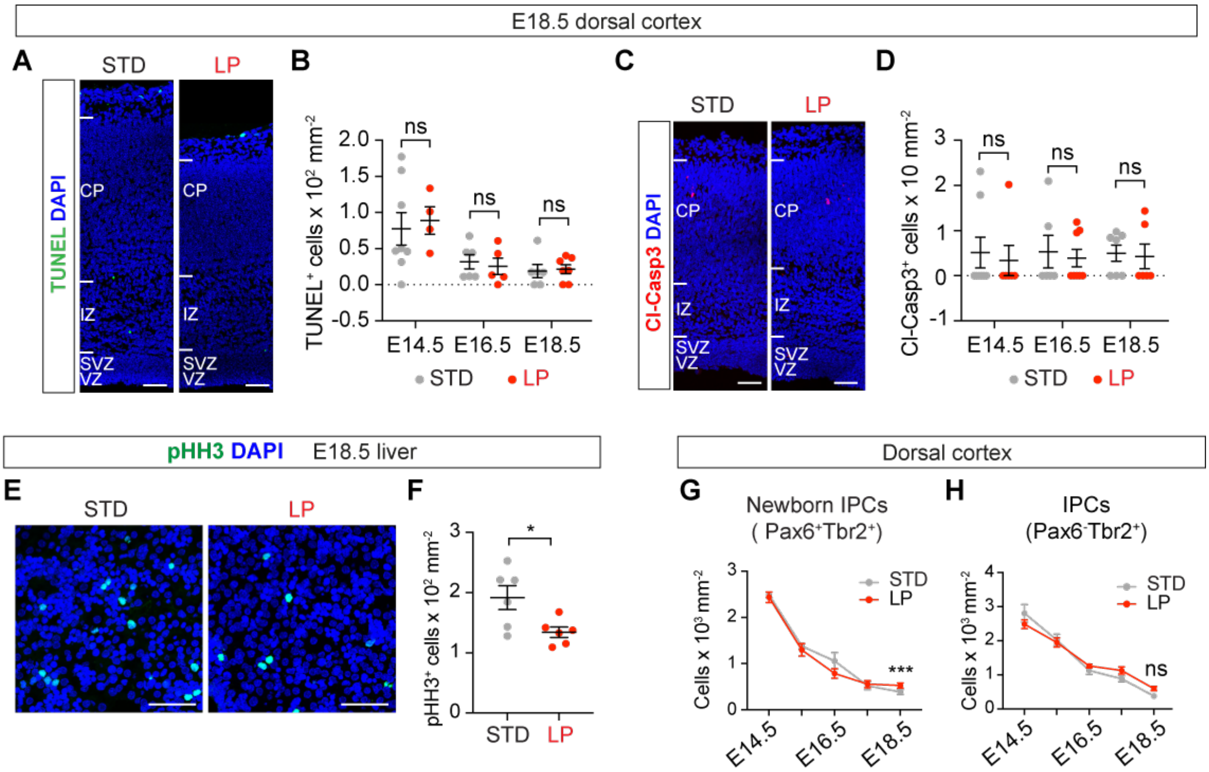


**Figure S2. FGR does not induce cortical apoptosis but it decreases liver mitoses, Related to Figures 1 and 2.**

(A and B) TUNEL assay for apoptotic cells (green) and DAPI staining (blue) in STD and LP dorsal cortices of E18.5 (A) and quantifications of TUNEL$^+$ cells (B) at E14.5, E16.5 and E18.5 (n = 4 to 8 animals from 4 to 6 dams per group). Scale bar, 50 μm.

(C and D) Cleaved Caspase 3 (Cl-Casp-3) staining for apoptotic cells (red) and DAPI staining (blue) in STD and LP dorsal cortices of E18.5 (A) and quantifications of Cl-Casp-3$^+$ cells (B) at E14.5, E16.5 and E18.5 (n = 6 – 8 animals from 4 - 6 dams per group). Scale bar, 50 μm.

(E) E18.5 livers of STD or LP embryos labelled for mitoses (pHH3, green) and nuclei (DAPI, blue). Scale bar, 100 μm.

(F) Quantification of the numbers of pHH3$^+$ cells in (E).

(G and H) Quantifications from the same dataset as Figure 2B showing the numbers of newborn IPCs (Pax6$^+$Tbr2$^+$) and IPCs (Pax6$^-$Tbr2$^+$) in the STD and LP dorsal cortices from E14.5 to E18.5.

Data are presented as mean ± SEM. *p* values were calculated using a linear mixed-effects model (see Methods). $*p < 0.05$; $***p < 0.001$; ns, not significant.

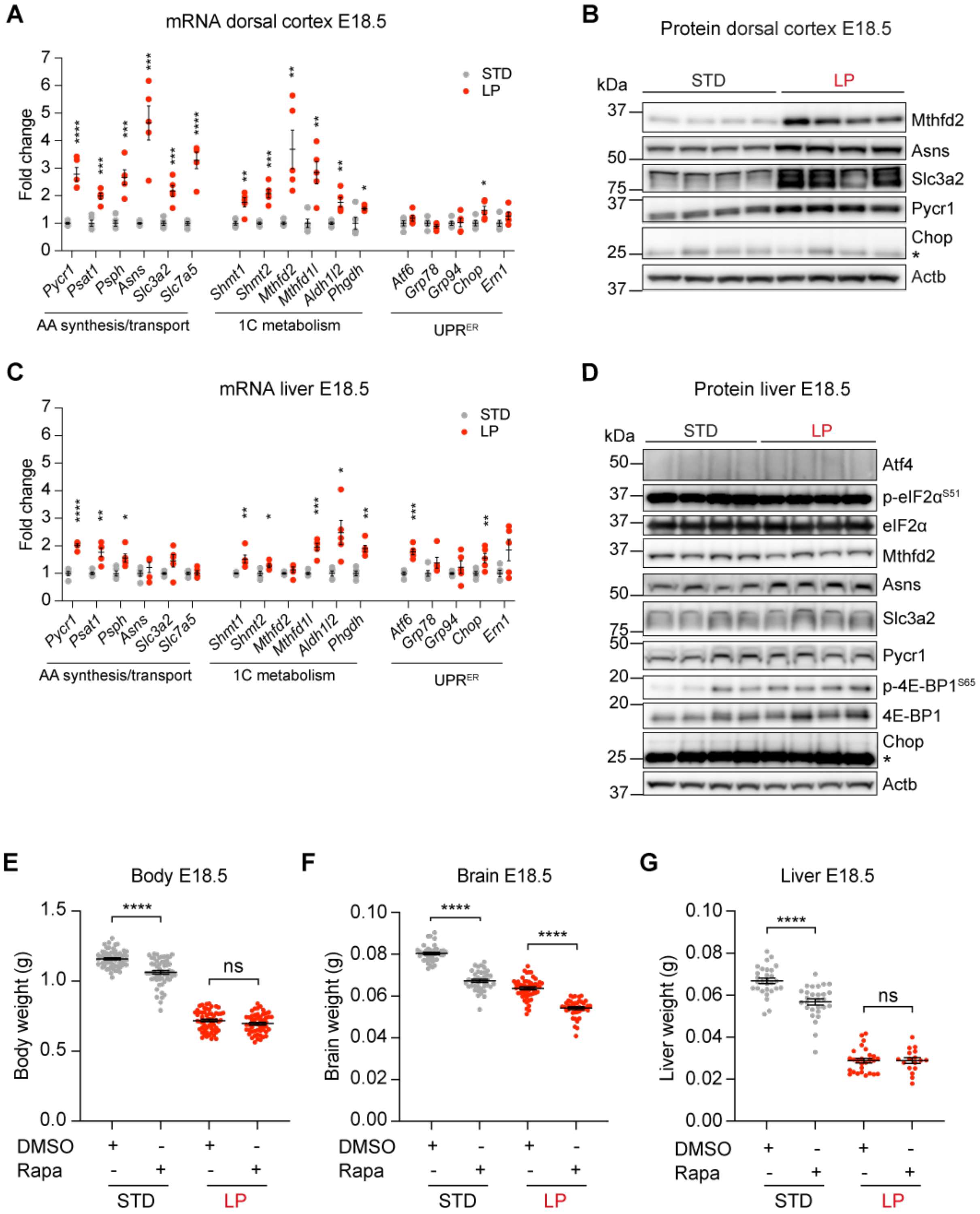

A
mRNA dorsal cortex E18.5
Fold change
7
6
5
4
3
2
1
0
STD
LP
**** *** *** *** *** ****
** *** ** ** ** *
*
Pycr1
Psat1
Psph
Asns
Slc3a2
Slc7a5
AA synthesis/transport
Shmt1
Shmt2
Mthfd2
Mthfd1l
Aldh1l2
Phgdh
1C metabolism
Atf6
Grp78
Grp94
Chop
Ern1
$UPR^{ER}$
B
Protein dorsal cortex E18.5
kDa
STD
LP
37
Mthfd2
50
Asns
75
Slc3a2
37
Pycr1
25
Chop
*
37
Actb
C
mRNA liver E18.5
Fold change
7
6
5
4
3
2
1
0
STD
LP
**** ** *
** * *** * **
*** **
Pycr1
Psat1
Psph
Asns
Slc3a2
Slc7a5
AA synthesis/transport
Shmt1
Shmt2
Mthfd2
Mthfd1l
Aldh1l2
Phgdh
1C metabolism
Atf6
Grp78
Grp94
Chop
Ern1
$UPR^{ER}$
D
Protein liver E18.5
kDa
STD
LP
50
Atf4
37
p-eIF2α$^{S51}$
37
eIF2α
37
Mthfd2
50
Asns
75
Slc3a2
50
Pycr1
20
p-4E-BP1$^{S65}$
20
4E-BP1
25
Chop
*
37
Actb
E
Body E18.5
Body weight (g)
1.5
1.0
0.5
0.0
****
ns
DMSO + - + -
Rapa - + - +
STD
LP
F
Brain E18.5
Brain weight (g)
0.10
0.08
0.06
0.04
0.02
0.00
****
****
DMSO + - + -
Rapa - + - +
STD
LP
G
Liver E18.5
Liver weight (g)
0.10
0.08
0.06
0.04
0.02
0.00
****
ns
DMSO + - + -
Rapa - + - +
STD
LP

**Figure S3. The cortex upregulates anabolic genes and is sensitive to rapamycin more than the liver during FGR, Related to Figures 3 and 4.**

(A) Dorsal cortex, LP relative to STD fold changes of mRNA expression, measured by RT-qPCR at E18.5, of genes involved in amino-acid synthesis and transport, one carbon metabolism and the $UPR^{ER}$. (n = 5 animals from 5 dams per group).

(B) Western blot analysis of indicated proteins in E18.5 dorsal cortex of STD and LP fetuses. *indicates a non-specific band that does not correspond to Chop.

(C) Liver, LP relative to STD fold changes of mRNA expression, measured by RT-qPCR at E18.5, of genes involved in amino-acid synthesis and transport, one carbon metabolism and the $UPR^{ER}$. (n = 5 animals from 5 dams per group).

(D) Western blot analysis of indicated proteins in E18.5 liver of STD or LP fetuses. *indicates a non-specific band that does not correspond to Chop.

(E – G) Weights of body, brain and liver of E18.5 STD or LP fetuses treated with Rapamycin (Rapa) or DMSO at E16.5 and E17.5. All measurements and numbers of animals and dams are provided in **Table S3**.

Data are presented as mean ± SEM. For (A) and (B), $p$ values were calculated using an unpaired two-tailed Student’s $t$ test. For (E) - (G), $p$ values were calculated using two-way ANOVA with Šídák’s multiple comparison test. *$p < 0.05$, **$p < 0.01$, ***$p < 0.001$, ****$p < 0.0001$; ns, not significant.

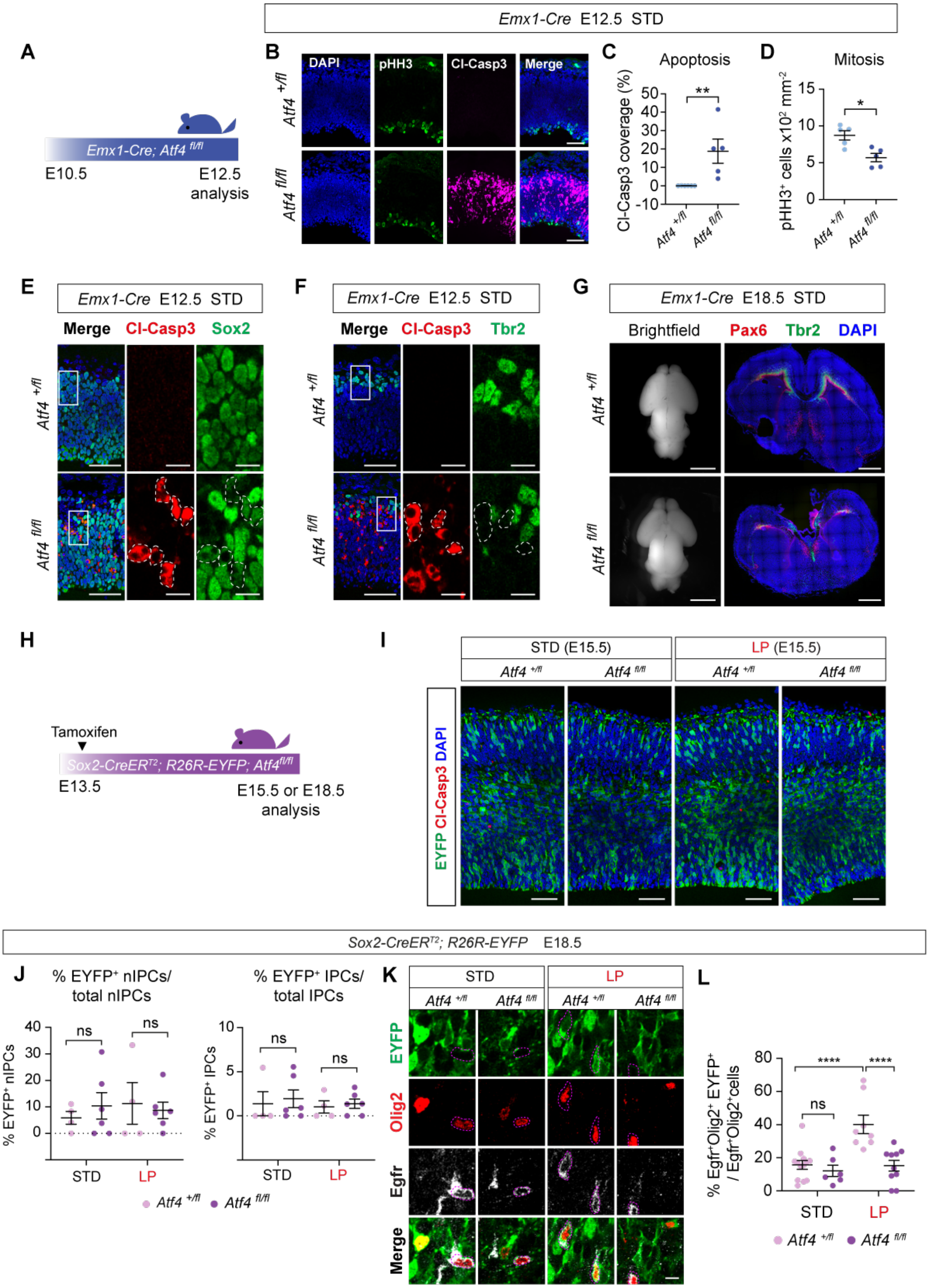

*Emx1-Cre* E12.5 STD
A
*Emx1-Cre; Atf4* $^{fl/fl}$
E10.5
E12.5 analysis
B
DAPI
pHH3
Cl-Casp3
Merge
*Atf4* $^{+/fl}$
*Atf4* $^{fl/fl}$
C
Apoptosis
Cl-Casp3 coverage (%)
50
40
30
20
10
0
-10
**
*Atf4* $^{+/fl}$
*Atf4* $^{fl/fl}$
D
Mitosis
$pHH3^+$ cells $x10^2$ $mm^{-2}$
15
10
5
0
*
*Atf4* $^{+/fl}$
*Atf4* $^{fl/fl}$
E
*Emx1-Cre* E12.5 STD
Merge
Cl-Casp3
Sox2
*Atf4* $^{+/fl}$
*Atf4* $^{fl/fl}$
F
*Emx1-Cre* E12.5 STD
Merge
Cl-Casp3
Tbr2
*Atf4* $^{+/fl}$
*Atf4* $^{fl/fl}$
G
*Emx1-Cre* E18.5 STD
Brightfield
Pax6 Tbr2 DAPI
*Atf4* $^{+/fl}$
*Atf4* $^{fl/fl}$
H
Tamoxifen
*Sox2-CreER* $^{T2}$*; R26R-EYFP; Atf4* $^{fl/fl}$
E13.5
E15.5 or E18.5 analysis
I
STD (E15.5)
LP (E15.5)
*Atf4* $^{+/fl}$
*Atf4* $^{fl/fl}$
*Atf4* $^{+/fl}$
*Atf4* $^{fl/fl}$
EYFP Cl-Casp3 DAPI
*Sox2-CreER* $^{T2}$*; R26R-EYFP* E18.5
J
% $EYFP^+$ nIPCs/ total nIPCs
% $EYFP^+$ nIPCs
40
30
20
10
0
ns
ns
STD
LP
% $EYFP^+$ IPCs/ total IPCs
% $EYFP^+$ IPCs
10
5
0
ns
ns
STD
LP
*Atf4* $^{+/fl}$
*Atf4* $^{fl/fl}$
K
STD
LP
*Atf4* $^{+/fl}$
*Atf4* $^{fl/fl}$
*Atf4* $^{+/fl}$
*Atf4* $^{fl/fl}$
EYFP
Olig2
Egfr
Merge
L
% $Egfr^+Olig2^+$ $EYFP^+$ / $Egfr^+Olig2^+$cells
80
60
40
20
0
****
****
ns
STD
LP
*Atf4* $^{+/fl}$
*Atf4* $^{fl/fl}$

**Figure S4. Early and late requirements for*Atf4* in RGC survival and MIPC progression during brain sparing, Related to Figure 5.**

(A) Schematic of early conditional KO (cKO) of *Atf4* in the dorsal cortex using *Emx1*-Cre (Emx1-$CreER;Atf4^{fl/fl}$), abbreviated as $Atf4^{flfl}$ in panels B-G. The control genotype was $Emx1\text{-}Cre;Atf4^{+/fl}$, abbreviated as $Atf4^{+/fl}$ in panels B-G.

(B) E12.5 STD dorsal cortices of $Atf4^{+/fl}$ and $Atf4^{flfl}$ embryos labelled for pHH3 (green), cleaved Caspase 3 (Cl-Casp3, red) and DAPI (blue). Scale bar, 50 μm.

(C and D) Quantification of the Cl-$Casp3^{+}$ coverage and the number of $pHH3^{+}$ cells (B) (n = 5 animals from 2 dams per group).

(E) E12.5 STD dorsal cortices of $Atf4^{+/fl}$ and $Atf4^{flfl}$ embryos labelled for Cl-Casp3 (red), Sox2 (green) and DAPI (blue). Scale bar represents 50 μm for overview (left panel) and 10 μm for zoomed images (middle and right panels).

(F) E12.5 STD dorsal cortices of $Atf4^{+/fl}$ and $Atf4^{flfl}$ embryos labelled for Cl-Casp3 (red), Tbr2 (green) and DAPI (blue). Scale bar represents 50 μm for overview (left panel) and 10 μm for zoomed images (middle and right panels).

(G) E18.5 brains of $Atf4^{+/fl}$ and $Atf4^{flfl}$ embryos imaged in brightfield (left panel) and labelled for Pax6 (red), Tbr2 (green) and DAPI (blue) (right panel). Scale bar, 0.25 cm for brightfield images and 0.5 mm for immunofluorescent images.

(H) Schematic of late tamoxifen-induced conditional KO (cKO) of *Atf4* from E13.5 using $Sox2\text{-}CreER^{T2}$ with an EYFP reporter (Sox2-$CreER^{T2};Atf4^{fl/fl};R26R\text{-}EYFP$), abbreviated as $Atf4^{flfl}$ in panels I-L. The control genotype was $Sox2\text{-}CreER^{T2};Atf4^{+/fl};R26R\text{-}EYFP$, abbreviated as $Atf4^{+/fl}$ in panels I-L.

(I) E18.5 $Atf4^{flfl}$ and $Atf4^{+/fl}$ dorsal cortices labelled for EYFP (green), Cl-Casp3 (red) and DAPI (blue). Scale bar, 50 μm.

(J) Quantification of the same dataset used in Figure 5D, showing the percentage of nIPCs or IPCs that are $EYFP^{+}$ is similar in $Atf4^{flfl}$ and $Atf4^{+/fl}$ dorsal cortices at E18.5 (n = 4 to 6 animals from 2 to 3 dams per group).

(K) E18.5 $Atf4^{flfl}$ and $Atf4^{+/fl}$ dorsal cortices labelled for EYFP (green), Egfr (gray) and Olig2 (red). Scale bar, 10 μm.

(L) Quantification of percentage of $Egfr^{+}Olig2^{+}$ MIPCs that are $EYFP^{+}$ from (K) (n = 7 to 13 animals from 4 to 6 dams per group).

Data are presented as mean ± SEM. For (C) and (D), *p* values were calculated using unpaired two-tailed Student’s *t* test. For (J), (K) and (L), *p* values were calculated using two-way ANOVA with Šídák’s multiple comparison test was used. *$p < 0.05$; **$p < 0.01$; ****$p < 0.0001$; ns, not significant.

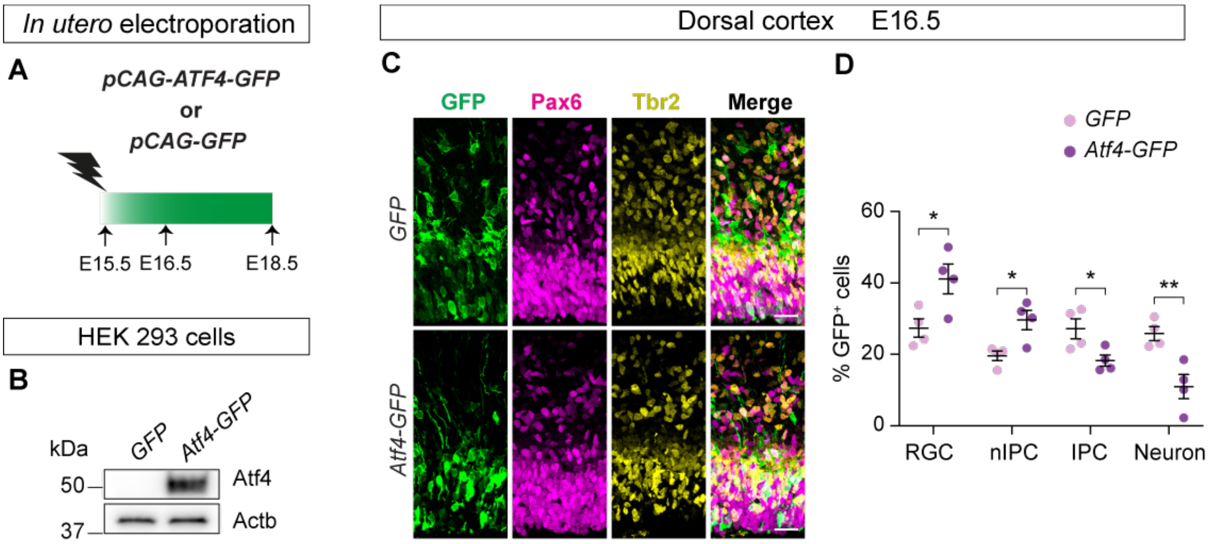


**Figure S5. Constitutive Atf4 expression in RGC lineages favors stem cell self-renewal over neurogenesis, Related to Figure 6.**

(A) Schematic showing *in utero* electroporation (IUE) of plasmids expressing *Atf4-GFP* or *GFP* into radial glial lineages at E15.5. Samples were collected for analysis at E16.5 or E18.5.

(B) Validation by western blot of Atf4 overexpression from the plasmid expressing *Atf4-GFP* but not GFP alone in HEK293 cells.

(C) Dorsal cortices from E16.5 STD embryos electroporated with Atf4-GFP or GFP expressing plasmids labelled for GFP (green), Pax6 (magenta) and Tbr2 (yellow). Scale bar, 50 μm.

(D) Quantification of the percentages of each of the indicated cell types within the $GFP^+$ cell population shown in (C).

Data are presented as mean ± SEM (n = 4 animals per group). p values were calculated using the unpaired two-tailed Student’s *t*-test. *$p < 0.05$; **$p < 0.01$.

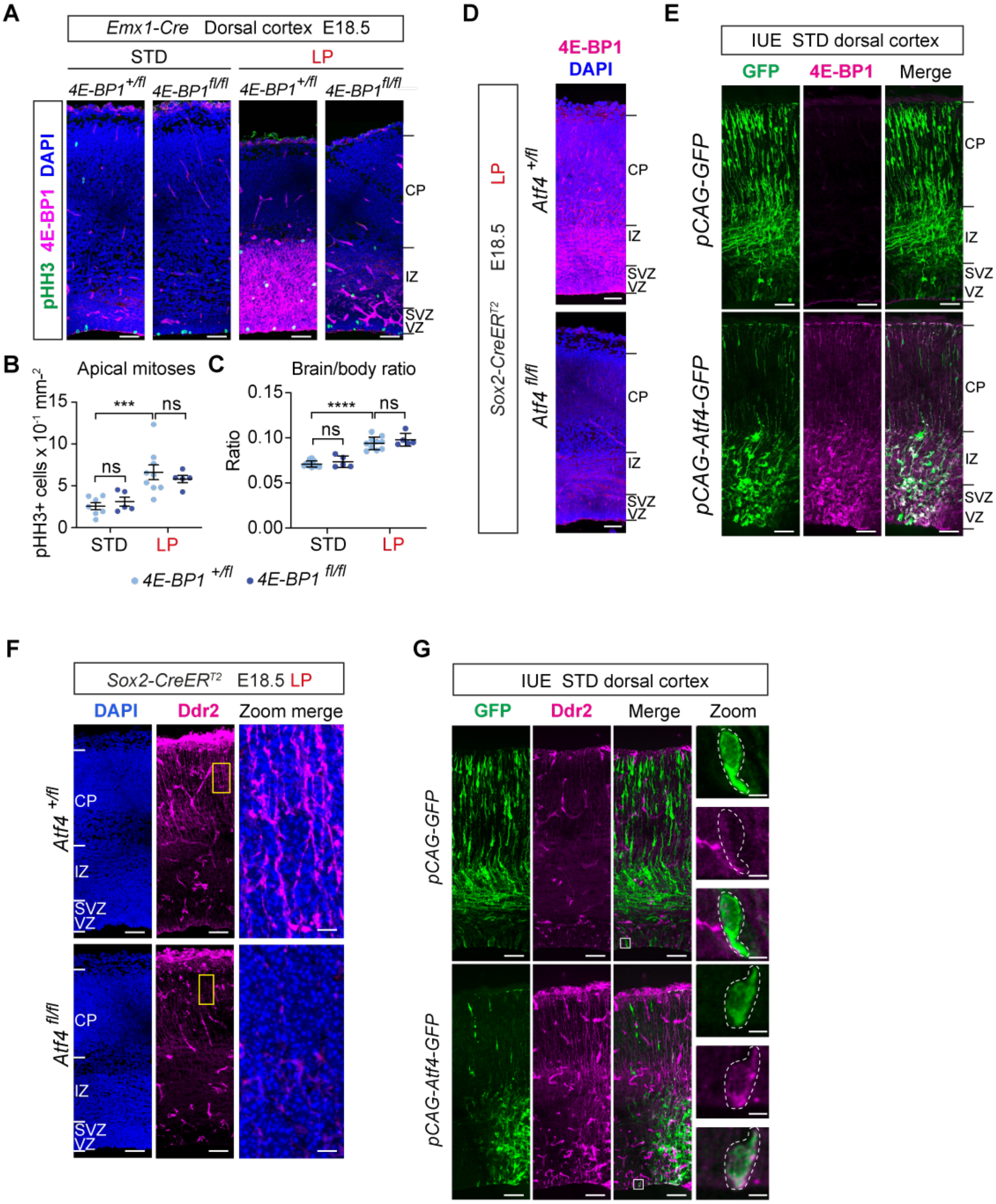



**Figure S6. Atf4 is necessary and sufficient to upregulate 4E-BP1 and Ddr2 in radial glia, Related to Figure 7.**

(A) E18.5 dorsal cortices of STD and LP embryos with or without *4E-BP1* cKO labelled for pHH3 (green), 4E-BP1 (magenta) and DAPI (blue). Emx1-*CreER;4E-BP1*$^{fl/fl}$ is abbreviated as *4E-BP1*$^{flfl}$ in panels A-C. The control genotype was *Emx1-Cre;4E-BP1*$^{+/fl}$, abbreviated as *4E-BP1*$^{+/fl}$ in panels A-C. Scale bar, 50 μm.

(B) Quantification of the numbers of $pHH3^+$ apical mitotic cells in (A) (n = 5 to 9 animals from 3 to 5 dams per group).

(C) Brain-to-body ratio at E18.5 in STD or LP embryos with or without *4E-BP1* cKO (n = 5 to 9 animals from 3 to 5 dams per group).

(D) E18.5 $Atf4^{flfl}$ or $Atf4^{+/fl}$ dorsal cortices of LP fetuses labelled for 4E-BP1 (magenta) and DAPI (blue). Atf4 was conditionally deleted from E13.5 using tamoxifen with *Sox2*-$CreER^{T2}$ (Sox2-$CreER^{T2}$*;*$Atf4^{fl/fl}$*;R26R-EYFP*), abbreviated as $Atf4^{flfl}$ in panels D and F. The control genotype was *Sox2*-$CreER^{T2}$*;*$Atf4^{+/fl}$*;R26R-EYFP*, abbreviated as $Atf4^{+/fl}$ in panels D and F. Scale bar, 50 μm.

(E) E18.5 dorsal cortices of STD fetuses electroporated with plasmids expressing GFP or Atf4-GFP, labelled for GFP (green) and 4E-BP1 (magenta). Scale bar, 50 μm.

(F) E18.5 $Atf4^{flfl}$ or $Atf4^{+/fl}$ dorsal cortices of LP fetuses labelled for Ddr2 (magenta) and DAPI (blue). Scale bar, 50 μm.

(G) E18.5 dorsal cortices of STD fetuses electroporated with plasmids expressing GFP or Atf4-GFP, labelled for GFP (green) and Ddr2 (magenta). Scale bar, 50 μm.

Data are presented as mean ± SEM. p values were calculated by two-way ANOVA with Šídák’s multiple comparison test. ***$p < 0.001$; ****$p < 0.0001$; ns, not significant.

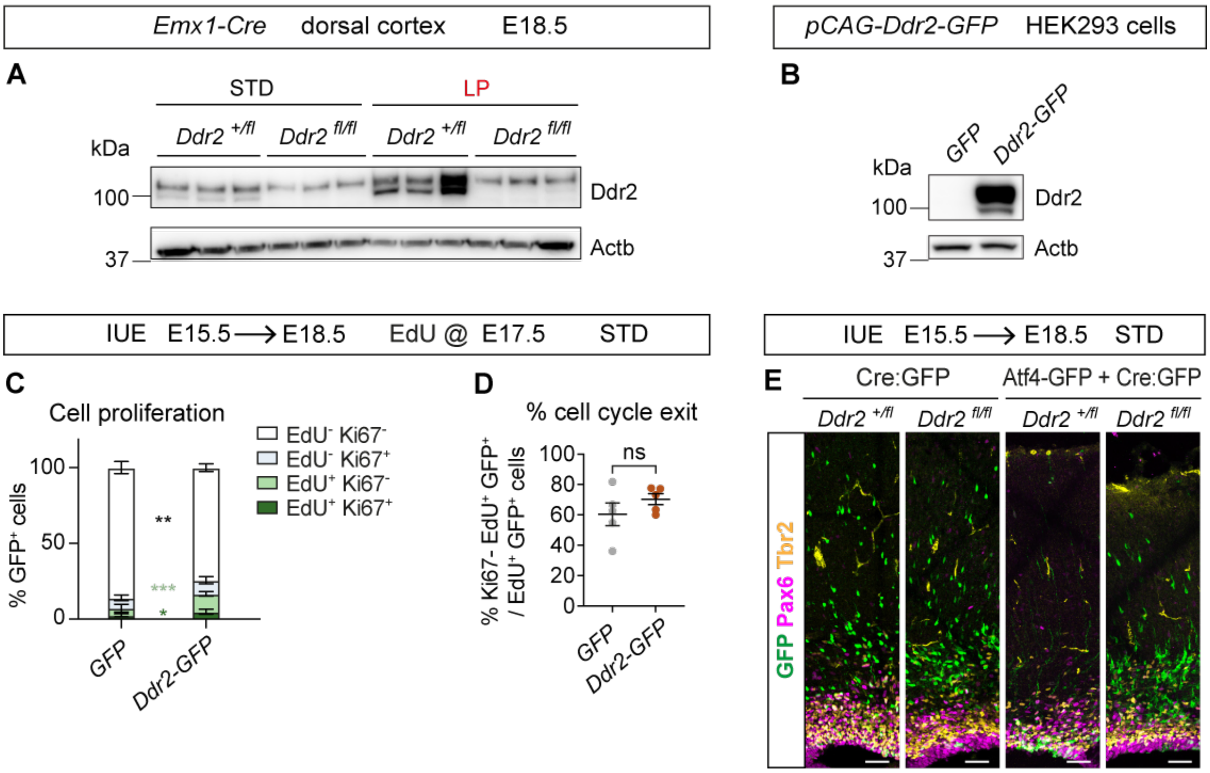


**Figure S7. Atf4 regulates RGC proliferation and neurogenesis via Ddr2, Related to Figures 7 and 8.**

(A) Western blot validation of conditional knockout of Ddr2 via *Emx1-Cre* from the dorsal cortex. The knockout results in the elimination of the lower Ddr2 band. The identity of the upper band is not known.

(B) Validation by western blot of Ddr2 overexpression from the plasmid expressing *Ddr2-GFP* but not GFP alone in HEK293 cells.

(C-D) Quantifications of cortical cell proliferation and the cell-cycle exit fraction at E18.5, following Ddr2 overexpression from E15.5 and EdU treatment at E17.5. Ddr2 promotes cell proliferation but does not significantly alter cell cycle exit. (n = 5 animals per group).

(E) Dorsal cortex from E18.5 embryos with $Ddr2^{+/fl}$ or $Ddr2^{fl/fl}$ genotypes electroporated with *Cre:GFP* or both *Atf4-GFP* and *Cre:GFP* expressing plasmids, and labelled for GFP (green), Pax6 (magenta) and Tbr2 (yellow). Scale bar, 50 $\mu$m.

Data are presented as mean ± SEM. Unpaired two-tailed Student’s *t* tests were used. *$p < 0.05$, **$p < 0.01$, ***$p < 0.001$; ns, not significant.

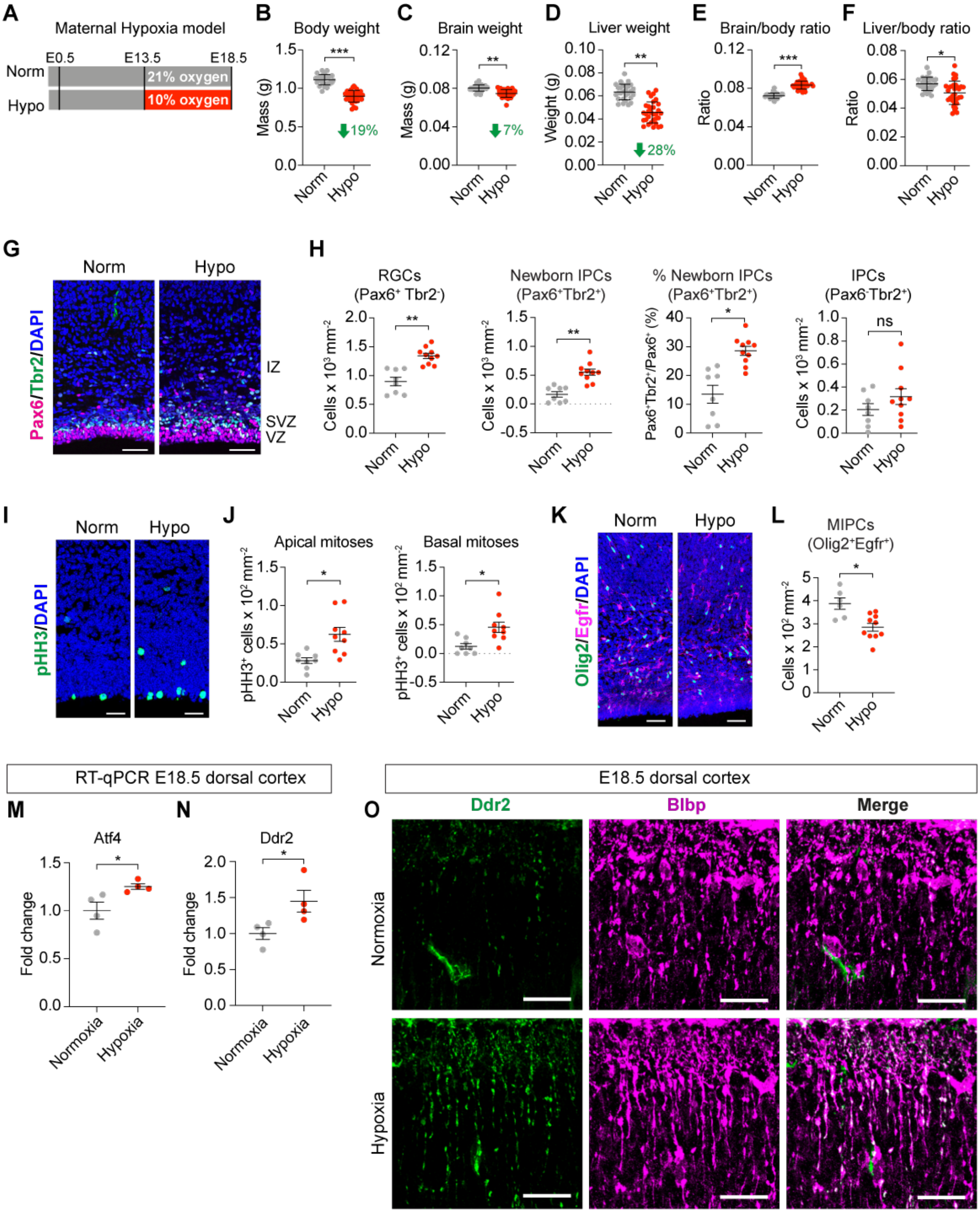


**Figure S8. Brain sparing and *Atf4-Ddr2* upregulation in a maternal hypoxia model of FGR, Related to Figure 8.**

(A) Diagram of the maternal hypoxia model. The normoxic control group (Norm) are exposed to 21% oxygen, and the hypoxic group (Hypo) are switched from 21% to 10% oxygen at E13.5.

(B - D) Body weights, brain weights and liver weights of Norm and Hypo embryos at E18.5. All measurements and numbers of embryos and dams are given in **Table S9**. (n = 28 - 32 fetuses from 4 – 5 dams per group).

(E - F) Brain-to-body and liver-to-body ratios of Norm and Hypo embryos at E18.5. (n = 28 - 32 fetuses from 4 – 5 dams per group).

(G) E18.5 dorsal cortices of Norm and Hypo embryos labelled for Pax6 (magenta), Tbr2 (green) and nuclei (DAPI, blue). Scale bar, 50 μm.

(H) Quantifications of the numbers of the indicated cell populations and the percentages of newborn IPCs in (G) (n = 8 to 10 animals from 4 to 5 dams per group).

(I) E18.5 dorsal cortices of Norm and Hypo embryos labelled with pHH3 (green) and DAPI (blue). Scale bar, 25 μm.

(J) Quantification of the numbers of $pHH3^+$ apical and basal mitoses in (I) (n = 8 to 10 animals from 4 to 5 dams per group).

(K) E18.5 dorsal cortices of Norm and Hypo embryos labelled with Olig2 (green), Egfr (magenta) and DAPI (blue). Scale bar, 50 μm.

(L) Quantification of the numbers of MIPCs shown in (K) (n = 6 to 10 animals from 3 to 5 dams per group).

(M and N) *Atf4* and *Ddr2* mRNA expression levels measured by RT-qPCR from dorsal cortical extracts of Norm and Hypo embryos at E18.5 (n = 4 animals from 4 dams per group).

(O) Dorsal cortices of Norm and Hypo embryos at E18.5 labelled for Ddr2 (green) and Blbp (magenta). Scale bar, 25 µm.

Data are presented as mean ± SEM. For (B) – (L), p values were calculated using a linear mixed-effects model (see Methods). For (M) and (N), p values were calculated using unpaired two-tailed Student’s *t* tests. *$p < 0.05$, **$p < 0.01$, ***$p < 0.001$; ns, not significant.
